# Compact synthetic promoters enable autonomous stress-sensing gene therapy circuits

**DOI:** 10.64898/2026.12.01.769473

**Authors:** Lucie Y. Guo, Yinglin Situ, Rain Wen, Xin Xia, Udit Gupta, Haoliang Huang, Liang Li, Cassidy Poon, Ruhi Sayana, Brent A. Bell, Alaine Castillo, Ian Peng, Christina Tsien, Heather V. Chang, Sydney C. Adcook, Ryan M. Jamiolkowski, Eeshika Mitra, Nuala O’Neill, Ryan Passino, Katherine E. Uyhazi, Brandon D. Anderson, Joshua L. Dunaief, Qi Cui, Michael S. Kapiloff, Brahim Chaqour, Kenneth S. Shindler, Ahmara G. Ross, Yang Hu, Lei S. Qi, Jeffrey L. Goldberg

**Affiliations:** Department of Ophthalmology, Scheie Eye Institute, University of Pennsylvania Perelman School of Medicine, Philadelphia PA; Department of Bioengineering, Stanford University, Palo Alto, CA; Spencer Center for Vision Research, Byers Eye Institute, Stanford University School of Medicine, Stanford University, Stanford CA; Present address: Milkomeda Capital Limited, Palo Alto, CA; Department of Bioengineering, University of Pennsylvania, Philadelphia, PA; Department of Neurosurgery, Perelman School of Medicine, University of Pennsylvania, Philadelphia PA; Department of Neurology, Perelman School of Medicine, University of Pennsylvania, Philadelphia PA; Department of Biomedical Data Science, Stanford University, Palo Alto CA; Sarafan ChEM-H, Stanford University, Palo Alto, CA; Chan Zuckerberg Biohub, San Francisco CA

## Abstract

Conventional gene therapies rely on constitutive transgene expression, limiting their ability to adapt to dynamic disease states. Here, we develop a sense-and-respond gene therapy platform that harnesses the unfolded protein response (UPR) to couple therapeutic gene expression to endogenous cellular stress. Using the ER stress-responsive CHOP promoter, we achieve relatively quiescent basal expression but robust injury-induced transgene expression in vivo. Rational promoter engineering through systematic truncation, amplification of stress-responsive elements, and removal of an inhibitory upstream open reading frame yields compact synthetic CHOP promoters (synCHOP) with enhanced injury-inducible activity. SynCHOP-driven neuroprotection is demonstrated in two mouse models of traumatic optic neuropathy, with the 355-bp synCHOP-E1 variant sustaining therapeutic efficacy for at least three months following optic nerve crush. We extend this platform to stress-inducible CRISPR activation using hyperdCas12a. Together, these findings establish a modular framework for autonomous, disease-responsive gene therapies with potential applicability across disorders associated with UPR dysregulation.

## Introduction

Gene therapy holds promise for the treatment of neurodegenerative diseases, including optic neuropathies that cause irreversible vision loss. Among available vectors, adeno-associated viruses (AAVs) have emerged as a leading platform^1^ due to their safety profile, long-term gene expression, and ability to transduce post-mitotic cells such as retinal neurons^2,3^. However, a key limitation of current AAV-based therapies is their limited ability to detect disease signals in real time and their reliance on constitutive promoters, which drive continuous transgene expression regardless of cellular context^4,5^. This lack of spatial or temporal control can lead to excessive or ectopic expression, potentially resulting in toxicity or off-target effects. Moreover, once delivered, AAVs persist in non-dividing cells without dilution^2,6^, underscoring the need for regulatory systems that can modulate transgene expression or activity of the encoded protein post-delivery. Synthetic circuits that can be compactly encoded on a single AAV vector would be beneficial for improving precision for in vivo applications.

Current strategies for inducible gene expression circuit construction are limited. Some strategies include small molecule activation and inhibition, and exogenous activation by optogenetic^7^, thermal^8^, ultrasound^9^, or magnetic^10^ cues, but each strategy has limitations for *in vivo* adoption, since they often require co-delivery of regulatory components and repeated external stimulation. Sensors built around a single molecular cue, such as the depletion of one microRNA or activation of one activity-dependent transcriptional program, are tied to that specific cue and do not always generalize across diseases with distinct molecular etiologies. Multi-component synthetic circuits can exceed AAV packaging capacity, which constrains the complexity of the regulatory logic that can be delivered. Therefore, there is an unmet need to build sense-and-respond gene expression platforms that autonomously sense pathological cellular states. Cell-specific promoters can restrict gene expression to defined cell populations^11–14^, whereas microRNA-mediated de-targeting suppresses expression in off-target tissues and cell classes^14–17^. These spatial regulatory strategies aim to improve the safety and specificity of gene therapy. Building on this, disease-responsive promoters^18,19^, in which transgene expression can be coupled to endogenous stress transcriptional programs, offer a promising route for coupling therapeutic gene expression to the disease state itself.

In the context of optic nerve injury and other retinal degenerative conditions, the endoplasmic reticulum (ER) stress response is a central pathway in multiple diseases in the eye^20^ and other organs, with key roles in oxidative stress, mitochondrial dysfunction, autophagy and metabolism. The ER functions as a quality-control organelle for proteostasis, by only allowing normally folded proteins to be assembled into oligomeric complexes and to exit its vesicles. Persistently misfolded proteins accumulate and lead to ER stress, which elicits the unfolded protein response (UPR)^21^. The C/EBP homologous protein (CHOP) is a transcription factor that is ubiquitously expressed at a very low level^22^, but is highly activated during ER stress^21^. CHOP is the convergence point of three upstream UPR signaling branches, including protein kinase R-like endoplasmic reticulum kinase (PERK), activating transcription factor 6 (ATF6), and inositol requiring protein 1 (IRE1). CHOP pathway is upregulated within retinal ganglion cells (RGCs) within 3 days after optic nerve crush, and its expression is sustained until cell death^23^. Because CHOP sits at the convergence of the three principal UPR branches (rather than downstream of any single injury-specific program), its regulatory sequence offers a generalizable template for promoters that remain relatively transcriptionally quiescent and activated under stress conditions.

Here, we develop injury-responsive AAV gene therapy circuits by engineering and testing the synthetic CHOP promoters that can detect intracellular disease-relevant ER stress signals. We show that a CHOP-driven GFP reporter is strongly activated following optic nerve crush (ONC) and remains relatively quiescent in uninjured eyes. We further demonstrate that therapeutic expression of a constitutively active CaMKII isoform under CHOP promoter control promotes robust retinal ganglion cell (RGC) survival after ONC. Finally, we describe a series of rational promoter engineering strategies that enhance gene expression level and expand transgene expression across multiple retinal cell types in the setting of injury. These results establish the CHOP promoter and its synthetic variants (“synCHOP”) as modular and adaptable tools for “smart” gene therapy design, enabling condition-specific expression in the context of traumatic optic nerve injury.

## Results

### ER stress-responsive gene expression is dynamic and pharmacologically tunable

We tested the ER stress-responsiveness of the CHOP promoter (pCHOP) *in vitro*. First, we performed bulk RNA-sequencing following tunicamycin treatment, a known chemical inducer of ER stress, and confirmed upregulation of CHOP/DDIT3 and other ER-stress responsive genes (Fig. 1a). In HEK293T cells stably expressing GFP under the control of the native human CHOP promoter (pCHOP-GFP), tunicamycin treatment resulted in a strong and time-dependent increase in GFP fluorescence relative to DMSO controls, indicating activation of the CHOP promoter in response to ER stress (Fig. 1b-c). We next asked whether pCHOP activity could dynamically decrease as cells recovered from stress and re-activate upon reinjury. Using HEK293T cells stably expressing pCHOP-GFP, we treated with tunicamycin, isolated GFP-positive cells by fluorescence-activated cell sorting (FACS), then allowed the cells to recover in normal culture conditions for 2 weeks (Fig. 1d). The recovered cells were re-challenged with tunicamycin (or mock-treated with DMSO). Re-exposure to tunicamycin resulted in repeat increase in GFP-positive cells (Fig. 1e, Fig. S1), indicating that pCHOP activity can be repeatedly re-induced in response to subsequent cellular stress.

**Figure 1.**
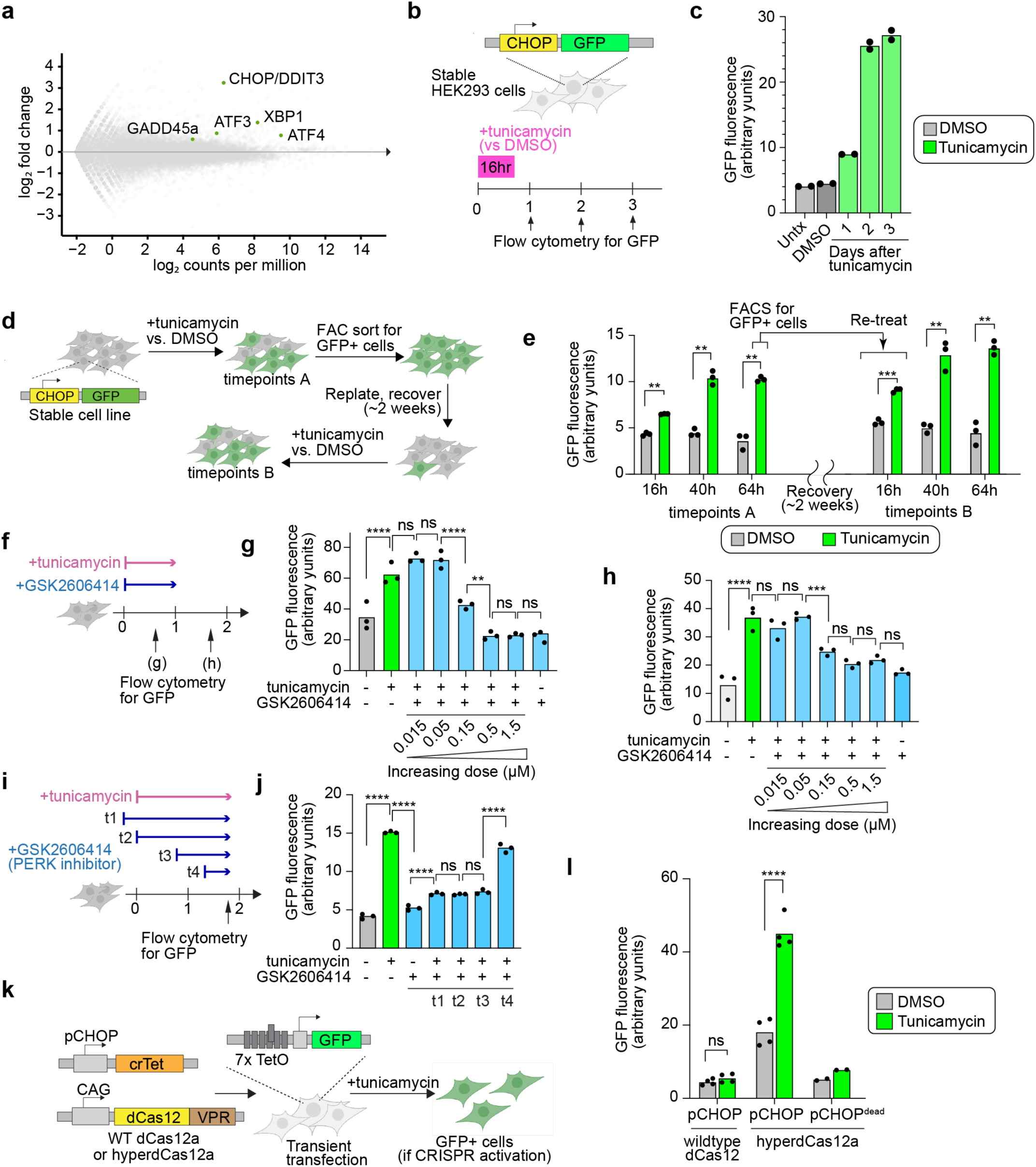
pCHOP drives dynamic ER stress-responsive and tunable gene expression. a, RNA sequencing shows activation of CHOP/DDIT3, along with other ER-stress responsive genes, upon 20 hours of tunicamycin treatment in HEK293T cells. **b**, Schematic of experiment. HEK293T cells stably expressing pCHOP-GFP were treated with tunicamycin for 16 hours, then GFP fluorescence levels were assessed at 1, 2, or 3 days after treatment. The untransfected (“untx”) and mock (DMSO)-treated controls were collected at 3 days after treatment**. c**, Flow cytometry results of GFP fluorescence at indicated timepoints. **d,** Schematic of experiment, where HEK293T cells stably expressing pCHOP-GFP were treated with tunicamycin (or mock-treated with DMSO), then FAC-sorted for only the GFP+ cells, then allowed to recover for 2 weeks, before being subjected to another round of tunicamycin treatment. **e**, Flow cytometry data from experiment described in d. **f-h**, Schematic of treatment of cells with tunicamycin and the orally bioavailable drug GSK2606414 at various doses. **i-j**, Schematic of treatment of cells with tunicamycin and the orally bioavailable drug GSK2606414 added at 4 staggered timepoints: t1 (2h before tunicamycin), t2 (0h, co-treatment), t3 (16h post tunicamycin), and t4 (40h post tunicamycin). **k**, Schematic of CRISPR activation experiment using pCHOP-driven crRNA and nuclease-deactivated Cas12a (dCas12a) fused to the transcriptional activator miniVPR. **l**, flow cytometry data of CRISPR activation. Statistics were performed with Welch’s unpaired t-test: p<0.0001 (****), p<0.001 (***), p<0.01 (**), p<0.05 (*), and non-significant (ns).

In gene therapy, the ability to externally modulate transgene expression would be highly desirable, particularly in cases where excessive or prolonged expression may be detrimental. We tested the effects on pCHOP of the orally bioavailable GSK2606414, a PERK inhibitor^24,25^ that acts upstream of the CHOP signaling pathway (Fig. 1f-j), and known to exert its own neuroprotective effects^24^. Treatment with GSK2606414 at various doses (Fig. 1f-h) and various timepoints before or after tunicamycin treatment (Fig. 1i-j) significantly reduced GFP fluorescence, indicating that transgene expression driven by this exogenous CHOP promoter can be attenuated externally through pharmacologic inhibition of ER stress signaling.

### ER stress-responsive CRISPR activation with hyperdCas12a

Next, we reasoned that pCHOP could be repurposed as a compact, endogenous sensor of ER stress to drive inducible CRISPR-based gene regulation, which is a design particularly well suited to CRISPR systems compatible with RNA polymerase II-driven guide RNA expression. Unlike the more widely used Cas9, the type V effector Cas12a (Cpf1) processes its own mature CRISPR RNAs (crRNAs) from a longer precursor array^26–28^. This intrinsic processing activity enables multiplexed gene targeting from a single transcript^26–28^ and decouples crRNA expression from its dependence on RNA polymerase III (Pol III) promoters, thus allowing the use of inducible RNA polymerase II (Pol II) promoters for crRNA^29^. In this way, crRNA expression can be wired to specific biological signals.

We asked whether pCHOP could drive ER stress-inducible expression of a crRNA targeting the Tet operator (crTet) in a HEK reporter line harboring a tetracycline-inducible TRE3G-GFP construct^27^. Co-transfection of pCHOP-crTet with dCas12a fused to the miniVPR transcriptional activator would yield GFP as a readout of successful CRISPR-mediated activation (Fig. 1k). To test whether the enhanced LbdCas12a variant hyperdCas12a^27^ could strengthen ER stress-inducible activation, we compared it directly with wild-type dCas12a-VPR (Fig. 1k). Upon tunicamycin treatment, pCHOP-crTet with hyperdCas12a-VPR produced a clear increase in GFP fluorescence, albeit with increased baseline GFP expression as well, whereas wild-type dCas12a-VPR failed to drive robust GFP expression either before or after treatment (Fig. 1l). This is consistent with the superior performance of hyperCas12a previously reported in inducible base editing systems^29^. Together, these results demonstrate that pCHOP can couple cellular injury signals to CRISPR-based gene regulation through inducible crRNA expression, with hyperdCas12a serving as a potent effector within this synthetic gene circuit.

### pCHOP drives injury-specific gene expression following optic nerve crush

DDIT3 (CHOP/GADD153) is a stress-responsive transcription factor with established roles in the integrated stress response and neuronal apoptosis, making it an attractive candidate for modulating the retinal ganglion cell (RGC) injury response. To identify a suitable *in vivo* system in which to interrogate DDIT3’s role, we surveyed publicly available retinal injury datasets^30–32^ for models with both temporal transcriptomic profiling and matched chromatin accessibility data covering the early-to-sustained injury window (Fig. S2). The optic nerve crush (ONC) mouse model satisfied these criteria, offering multiome coverage of RGCs and neuronal cells across the post-injury time course. To characterize the regulatory landscape in which DDIT3 operates and to identify co-regulated transcription factors, we first identified genes that were induced early (within 12-24 hours) and sustained over two weeks post-ONC (319 candidates)^31^. To focus on genes upregulated specifically in injured RGCs (and not other injured glial subtypes) which would be the primary target of the AAV2 serotype we intend to deliver intravitreally, we filtered the early-onset subset of DEGs to exclude those identified as upregulated in astrocytes, Müller glia, and microglia in single-cell RNA sequencing of retinal cell types post-ONC^32^, leaving 272 candidates. Lastly, we further filtered our list to transcription factors implicated in differential chromatin accessibility post-ONC via positive correlation (Pearson’s correlation coefficient > 0.5) between motif enrichment in differentially accessible regions from bulk ATAC-seq data and transcription factor gene expression from bulk RNA-seq data^30^. This filtering process confirmed DDIT3 among six candidate genes that met all criteria: Ddit3/CHOP, Sox11, Jun, Crem, Cebpd, and Tead1 (Fig. S2).

To evaluate whether pCHOP drives injury-specific expression *in vivo*, we packaged pCHOP-GFP into AAV2 vectors and delivered them via bilateral intravitreal injection into C57BL/6 mice. Optic nerve crush (ONC) was performed in the ipsilateral eye, with the contralateral eye serving as an uninjured control (Fig. 2a). Live imaging with confocal scanning laser ophthalmoscopy (cSLO) showed minimal GFP fluorescence in both eyes prior to injury (Fig. 2b). Following ONC, increase in GFP signal was observed in the injured eyes both at 3 days (Fig. S3a-c) and 7 days (Fig. 2c-d) after crush, with minimal expression in the uninjured contralateral retinas (Fig. 2b-d). Expression was strong at 7 days post-crush, consistent with activation of endogenous stress responses^23^.

**Figure 2.**
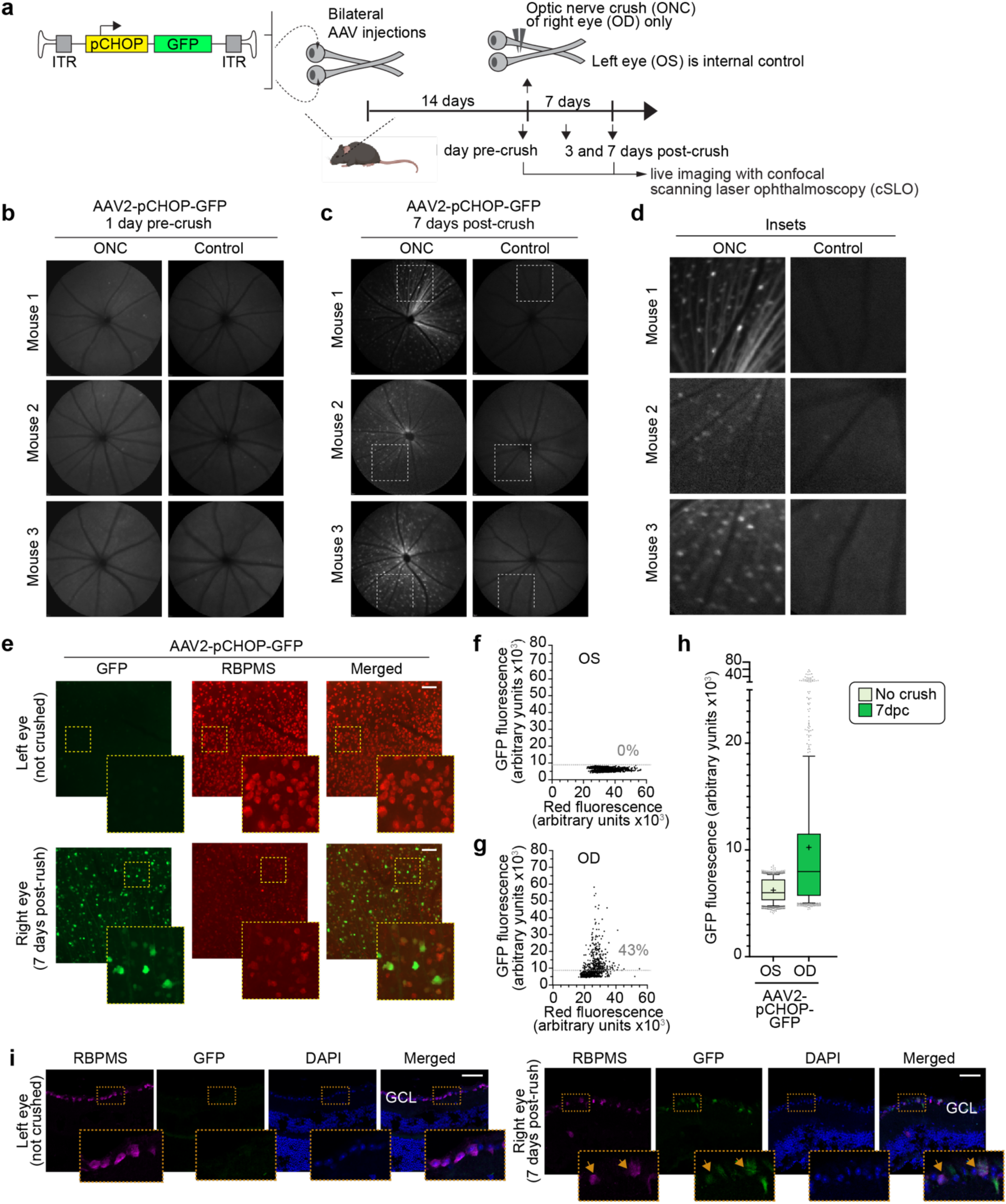
pCHOP drives injury-responsive gene expression after optic nerve crush. a, Schematic of *in vivo* experiment. Mice are injected with AAV2-pCHOP-GFP in both eyes, and optic nerve crush was performed in the right eye only. **b-d**) Live imaging by SLO of each retina at 1 day before crush (**b**) and 7 days after crush (**c-d**). **e**, Immunohistochemistry on retinal wet mounts, of RGCs (with RBPMS) and GFP. Scale bar indicates 50 µm. **f-g,** Single-cell fluorescence intensity quantitation of un-crushed and crushed eyes. **h**, Fluorescence quantitation of cells from immunofluorescence images of paired eyes from a representative animal (n = 1 animal). For each eye, 600–1,500 cells were quantified. Single-cell fluorescence measurements are presented descriptively. In the box-and-whisker plots, the boxes show the 25th to 75th percentiles (with the bar indicating the median and the cross indicating the mean), and the whiskers extend to the 10th and 90th percentiles, with individual data points shown for the lowest and highest 10% of each dataset. **i**, Representative immunofluorescence images of cryo-sectioned eyes of experiment described in panel b. Mice were injected with AAV2-pCHOP-GFP in both eyes, and optic nerve crush was performed in the right eye only. GCL, ganglion cell layer. Scale bar indicates 50 µm.

To determine cellular specificity, we performed immunostaining on retinal whole mounts (Fig. 2e-h) and cryosections (Fig. 2i). GFP expression was primarily restricted to the ganglion cell layer (Fig. 2i) and frequently co-localized with RBPMS, a marker of retinal ganglion cells (RGCs) (Fig. 2e-i). Using a custom automated single-cell segmentation pipeline based on RBPMS labeling (Fig. S4a-c, e) that was validated using image analysis and AI-based cell segmentation using Nikon-Elements NIS.ai software (Fig. S4d,f), we quantified GFP fluorescence across 600–1500 RGCs per condition. GFP signal was significantly elevated in injured eyes compared to uninjured controls (Fig. 2h), indicating injury-dependent activation of pCHOP in vivo. Notably, detectable GFP expression occurred in a subset of RBPMS+ cells (∼43%) following optic nerve crush (Fig. 2f-g), which may reflect either the AAV transduction efficiency and/or biological heterogeneity in the ER stress response within RGCs. To measure AAV transduction efficiency, we co-injected AAV-pCHOP-tdTomato with the constitutively expressing AAV-CBA-GFP into the same eye and assessed fluorescence after optic nerve crush (Fig. S3g). Out of all cells with detectable fluorescence, we observed GFP signal in 76% of these cells, tdTomato signal in 64% of cells, and 40% of cells expressed both colors (Fig. S3g). Therefore, pCHOP-driven GFP expression is not universal in every cell, likely reflecting both the incomplete efficiency of AAV transduction and biological heterogeneity in the ER stress responsive among RGCs, with a subset of injured neurons activating CHOP to a degree sufficient for transgene expression.

To explore the injury-responsive activity of other promoters, we tested the promoter of Gadd45a, another gene whose expression is known to increase after optic nerve crush^23^. AAV2 vector with pGadd45a-GFP was injected intravitreally and evaluated following ONC (Fig. S5), and demonstrated ONC-responsive GFP expression, although at lower intensities than pCHOP. As a control, we tested the frequently used mSncg promoter^13^ which is known to drive RGC-specific gene expression. Conversely, the mSncg promoter showed a decrease in expression following optic nerve crush (Fig. S3), possibly reflecting the downregulation of endogenous Sncg in damaged retina, as has been shown for other RGC-specific genes after optic nerve crush, including Thy1^33,34^ and Pou4f2^35^. Taken together, these results highlight the potential utility of injury-inducible promoters like pCHOP in injury response contexts where constitutive or cell-type-specific promoters may become suppressed under diseased conditions.

### pCHOP-driven expression of CaMKII promotes neuroprotection after optic nerve injury

To test whether CHOP-driven therapeutic gene expression could confer neuroprotection, we delivered AAV2-pCHOP-CaMKII(T286D), which expresses a constitutively active, neuroprotective isoform of CaMKII^36,3736,38^, into both eyes of mice. Since neuroprotection was observed even when the kinase is delivered during the post-injury regenerative window^36^, we reasoned that injury-triggered activation of CaMKII expression should still be effective. Following ONC, again in this cohort of animals, GFP fluorescence was increased in injured eyes, consistent with injury-induced activation of the promoter (Fig. 3a–c). To assess neuroprotection, retinal whole mounts were stained for the RGC marker RBPMS, and confocal images were acquired from three concentric zones spanning the central, mid-peripheral, and peripheral retina (Fig. 3a, right panel). Manual counts by a masked observer revealed significantly higher RGC survival in all zones of CaMKII-treated eyes compared to GFP controls, indicating that injury-inducible CaMKII expression mitigates RGC loss (Fig. 3d).

**Figure 3.**
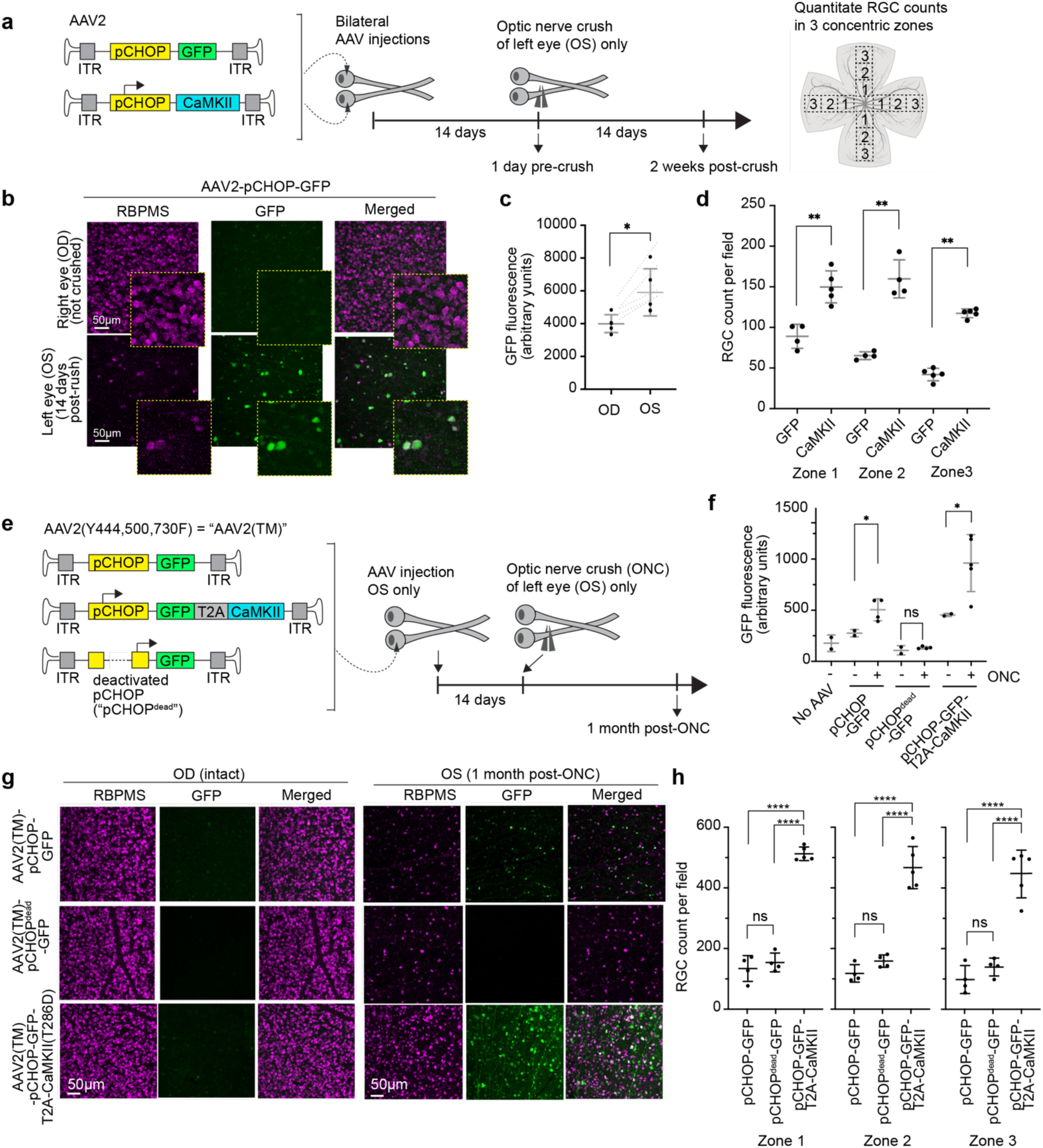
Stress-responsive neuroprotection with pCHOP-driven expression of CaMKII(T286D). a, Schematic of experiment. Mice are injected with AAV2-pCHOP-GFP or AAV2-pCHOP-CaMKII(T286D) in both eyes, and optic nerve crush was performed in the left eye only. The right panel shows zones on retina whole mount designated for microscopy. Zones 1, 2, and 3 were designated as a 4096 × 4096 pixel image covering ∼1270 × 1270 µm at 20x magnification on Zeiss confocal LSM 880, and 2-4 fields were taken per zone (as z-stack) for each retina. **b**, Immunofluorescence images of experiment in a. Scale bar indicates 50 µm. **c**, Mean GFP fluorescence values for each eye, measured using automated segmentation analysis. The mean ± s.d. as well as individual data points are shown for n = 5 independent animals. The P values were calculated using a paired two-tailed Student’s t-test; *P = 0.0114. Dotted lines were drawn to connect values for each mouse to facilitate comparison of this paired dataset. **d**, Manual quantitation by a masked observer of RGC count in three zones after optic nerve crush, for both AAV2-pCHOP-GFP and AAV2-pCHOP-CaMKII(T286D). **e**, Schematic of experiment. Mice are injected with AAV2(Y444,500,730F)-pCHOP-GFP, or AAV2(Y444,500,730F)-pCHOP-CaMKII, or AAV2(Y444,500,730F)-pCHOP^dead^-GFP in the left eye only, and optic nerve crush was performed in the left eye only. **f**, Mean GFP fluorescence values for each eye, measured using automated segmentation analysis. The mean ± s.d. as well as individual data points are shown for independent animals (n=4 for ONC experimental animals; n=2 for no-ONC controls). **g**, Immunofluorescence images. Scale bar indicates 50 µm. **h**, Automated quantitation of RGC count by RGCode (Masin et al., 2021) in three zones after optic nerve crush. Statistics were performed with unpaired t-test: p<0.0001 (****), p<0.001 (***), p<0.01 (**), p<0.05 (*), and non-significant (ns).

To further enhance transduction efficiency, particularly in RGCs after intravitreal injection, we used a triple tyrosine-to-phenylalanine mutant AAV2 capsid (Y444F, Y500F, Y730F; hereinafter referred to as “AAV2[TM]”), known to bypass proteasomal degradation and improve intracellular trafficking, to enhance RGC transduction^39^. Additionally, to enable simultaneous monitoring of promoter activity and therapeutic transgene expression, we linked GFP and CaMKII(T286D) using a self-cleaving T2A peptide, allowing both proteins to be translated from a single transcript. In this configuration, GFP serves as a proxy for CaMKII(T286D) expression. Because the downstream gene in a T2A configuration is typically expressed at a lower level than the upstream gene^40,41^, we intentionally positioned GFP upstream and CaMKII(T286D) downstream, so that GFP fluorescence would always equal or exceed CaMKII(T286D) protein levels. This ensures GFP serves as a conservative proxy that does not underrepresent any leaky CaMKII(T286D) expression.

We tested AAV2[TM]-pCHOP-GFP-T2A-CaMKII(T286D) in a ipsilateral injection paradigm (Fig. 3e) to eliminate theoretical confounding effect from inter-ocular signaling, as ipsilateral optic nerve injury may induce contralateral retinal responses through bilateral neuroinflammatory and glial activation pathways^42^. We employed AAV2[TM]-pCHOP-GFP-T2A-CaMKII(T286D) in ipsilateral eye for both intravitreal injection and optic nerve crush (Fig. 3e) to minimize any theoretical confounding effects from trans-chiasmal crosstalk. We again observed robust ONC-dependent GFP expression with AAV2[TM]-pCHOP-GFP-T2A-CaMKII(T286D) (Fig. 3f-g, Fig. S6), and automated RGC quantification showed greater neuronal survival compared to control vectors (Fig. 3h).

pCHOP is activated by the unfolded protein response (UPR) through binding of ER stress–responsive elements (ERSE) and amino acid–responsive elements (AARE) to transcription factors such as ATF6, NF-Y, and ATF4^43–45^. As an additional control, we included a CHOP promoter variant with stress-responsive elements removed (“CHOP^dead^”), which exhibited minimal injury-induced GFP expression as well as failure to rescue RGC number (Fig. 3e-h, Fig. S6).

Additionally, RBPMS channel was also quantified at the single-cell level using the same segmentation masks applied for GFP analysis (Fig. S6c). Crushed eyes overall exhibited lower RBPMS fluorescence intensity compared to uninjured eyes, consistent with the expected loss of RGCs and reduced RBPMS signal following optic nerve crush. Of note, despite the strong protection of RGC number (Fig. 3g-h), there is still a reduction in RBPMS fluorescence intensity (Fig. S5c); this is likely because RGCs that survive optic nerve injury downregulate mature RGC marker genes including RBPMS, paralleling well-documented post-injury downregulation of other RGC-enriched genes such as Thy1, Sncg, and Pou4f2^33–35^. Together, these results demonstrate that pCHOP can be used to drive therapeutic transgene expression in an injury-specific manner and that CaMKII(T286D), when expressed under ER stress-inducible conditions, confers measurable neuroprotection after optic nerve injury.

### Rational engineering of pCHOP enhances gene expression

To rationally engineer pCHOP performance as an injury-inducible regulatory element, we collated all published elements of the CHOP promoter, including the ER-stress inducible element (ERSE)^44,46^, amino acid-responsive element (AARE)^47,48^, activator-protein 1 (AP-1)^43^, and basal Sp1 elements^49,50^ (Fig. 4a). We designed a focused panel of truncation variants by truncating 5′ and 3′ regions (Fig. 4c,f), and by selectively amplifying consensus ERSE and AARE motifs to increase transcription factor recruitment (Fig. 4h,i,j). Promoter variants were evaluated in HEK293T cells with and without tunicamycin-induced ER stress (Fig. 4b). Unlike the stable cell line (Fig. 1b), transiently transfected cells were expected to exhibit high baseline expression and a reduced dynamic range upon treatment, due to higher copy number of transfected DNA compared to stably integrated reporter cells. Accordingly, transfecting a smaller quantity of DNA results in lower baseline GFP expression and slightly higher inducibility (Fig. S7). Nonetheless, this assay was intended as a screening platform to compare relative performance across promoter designs. Flow cytometry screening of the 5’ truncation series revealed that promoter activity was largely preserved up to the A6 variant, whereas the more extensive A7 truncation markedly reduced tunicamycin-induced expression, suggesting that essential upstream regulatory elements were lost in A7 (Fig. 4c-e). In the 3’ truncation series, the B1 design produced substantially higher stress-induced expression (Fig. 4f-g), although higher baseline as well. Further deletion (B2, B4, B6) abolished inducible activity (Fig. 4g). ERSE duplications (Fig. 4h-i, Fig. S6) and AARE duplications (Fig. 4j-k) exhibited 2-3x greater GFP expression upon tunicamycin treatment, although these gains were smaller than those achieved by the B1 design. Combining ERSE and AARE amplifications within the B1 backbone produced negligible additional enhancement (Fig. 4l-m).

**Figure 4.**
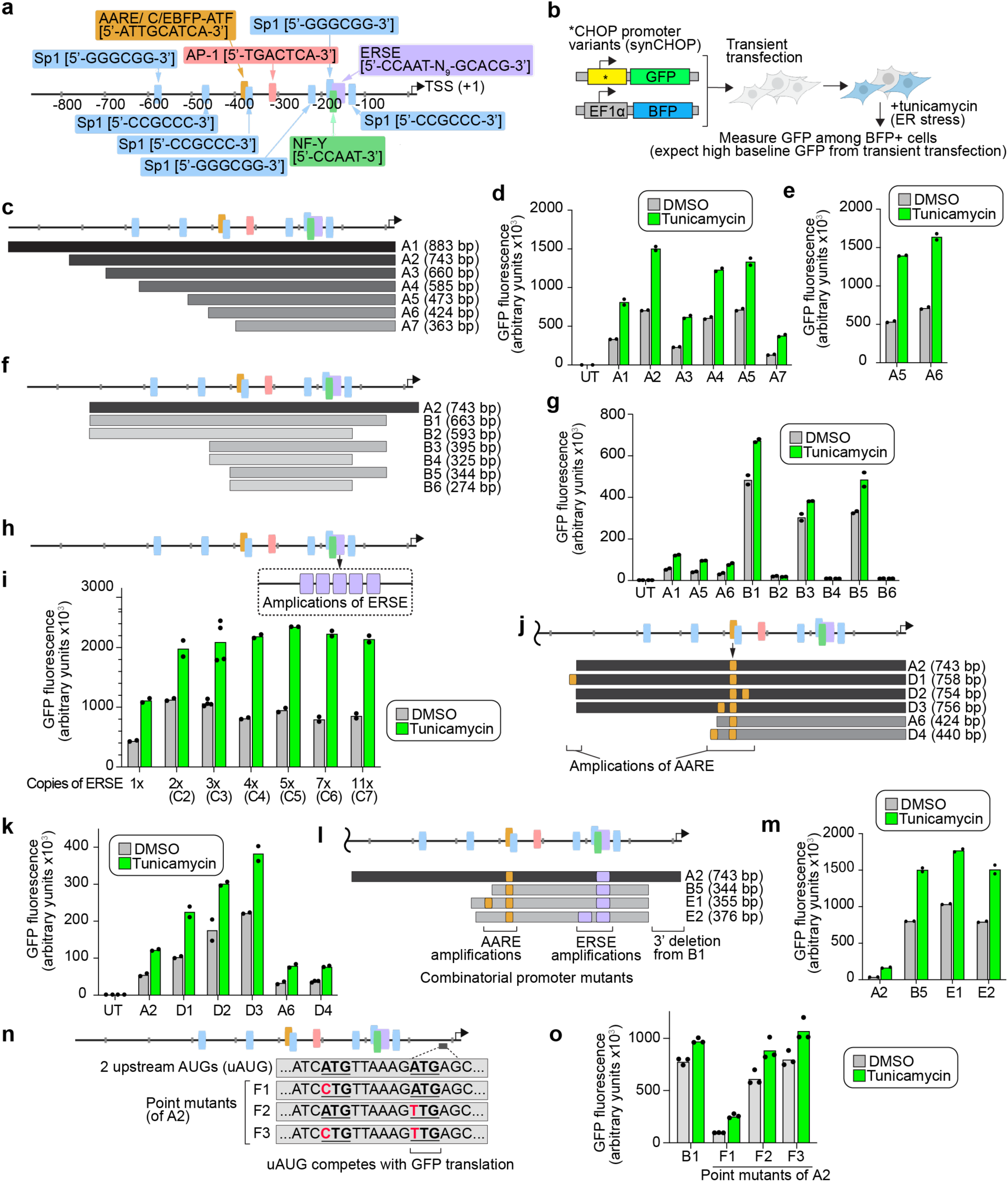
Rational engineering of CHOP promoter. **a**, Schematic of the endogenous human CHOP promoter annotated with known regulatory elements. **b**, Schematic of experiment. Transient transfections in HEK293T cells and treatment with the ER-stress inducer tunicamycin. **c**, Designs of 5’ truncations of the CHOP promoter. **d-e**, Flow cytometry results of promoter designs from panels c. **f**, Designs of 3’ and 5’ truncations of CHOP promoter. **g**, Flow cytometry results of promoter designs from panels f. **h**, Designs of duplications of the ERSE. **i**, Flow cytometry results of promoter designs from panels h. **j,** Designs of duplications of the AARE. **k**, flow cytometry results of promoter designs from panel j. **l**, Designs of combinatorial ERSE + AARE duplications. **m**, Flow cytometry results of promoter designs from panels l. **n**, schematic of 2 upstream start codons (uAUGs) and point mutations that abrogate them. **o**, flow cytometry results of designs from panel n. Data are presented as mean ± s.d., with individual data points representing independently transfected cell culture replicates (n = 2-4 per condition, unless otherwise indicated). Each flow cytometry plot represents an independent experiment, with matched acquisition and gating parameters applied across conditions within each experiment. Fluorescence intensities are reported in arbitrary units and are intended for within-panel comparisons only, as absolute fluorescence values may vary across independent experiments due to differences in instrument calibration and acquisition settings.

To further dissect the mechanism underlying the substantially increased expression of the B1 variant, we note that the deleted region contains two upstream AUGs (uAUGs) (Fig. 4n). The second uAUG is known to encode a peptide that causes ribosome elongation stalling and inhibits downstream translation^51,52^. Consistent with this, point mutation of the second uAUG increases GFP expression to levels comparable to the B1 variant, whereas point mutation of the first uAUG has no effect (Fig. 4n–o). The dispensability of the first uAUG rules out a simple ribosome scanning or AUG competition model, and instead implicates the specific peptide sequence encoded by the second uORF as the inhibitory element. To further confirm the role of ribosome stalling, we generated truncation mutants that place the second uAUG in-frame with the downstream GFP coding sequence, which results in high GFP expression, and truncation mutants that place it out-of-frame, which results in lower GFP (Fig. S8). These findings demonstrate that removal of an endogenous inhibitory uORF from a stress-responsive promoter can enhance AAV transgene expression.

We next tested the top candidate engineered CHOP promoters (hereinafter referred to as “synCHOP”) *in vivo* to more accurately determine promoter dynamic range after injury. Engineered CHOP promoters were packaged into AAV7m8 vectors driving the neuroprotective kinase CaMKII(T286D) and delivered by intravitreal injection, followed by ipsilateral ONC (Fig. 5a). AAV7m8 was selected to assess promoter behavior in a broader range of retinal cell types beyond RGCs, as AAV7m8 efficiently transduces inner and outer retinal layers^53^. Compared to A2 pCHOP, several engineered promoters (“synCHOP”) drove stronger GFP expression in RGCs before and after ONC (Fig. 5b-d, Fig. S9). The B1 variant significantly outperformed the others, such that the GFP intensity exceeded saturation when displayed with same parameters as images of other variants. Representative images of the B1 construct are displayed using a reduced intensity display range, to avoid saturation of the GFP channel, and shown alongside A2 which is shown with identical display settings (Fig. 5c).

**Figure 5.**
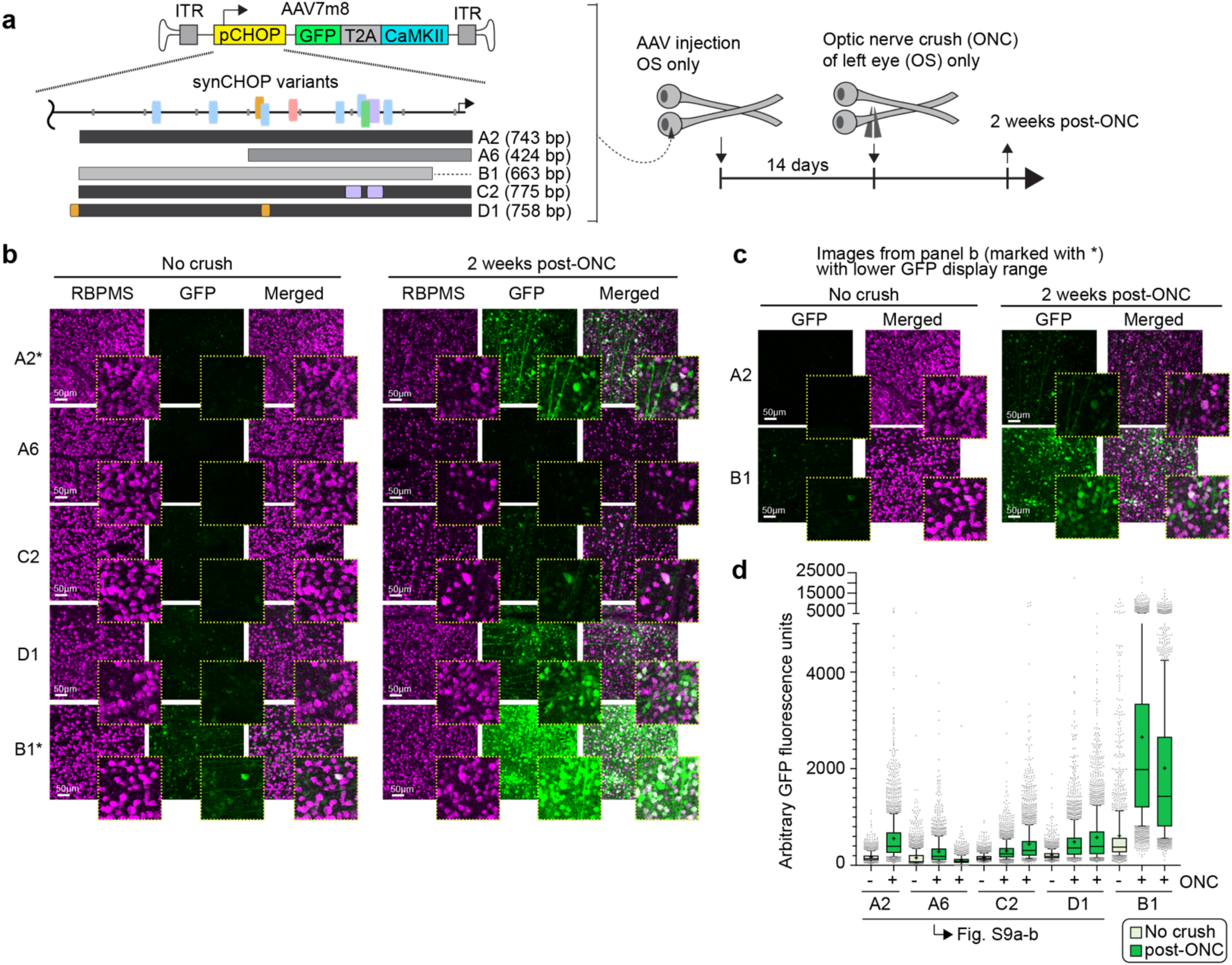
Enhanced stress-responsive gene expression by synCHOP. **a**, Schematic of experiment. AAV7m8 vectors containing synthetic CHOP promoters (synCHOP) driving CaMKII(T286D) were administered by intravitreal injection into left eye only, and optic nerve crush was performed in left eye only, and eyes were examined 2 weeks after optic nerve crush. **b**, Immunofluorescence images of experiment described in panel a. Note that GFP expression in the B1 post-crush sample exceeded saturation. The images of A2 and B1, marked with (*), are reproduced in panel c. **c**, To facilitate visualization, images marked with (*) are reproduced and displayed with a lower GFP intensity range to avoid saturation of the strong B1 GFP signal, and compared with A2 (WT) samples with identical image display settings. **d**, Fluorescence quantitation of cells from immunofluorescence images from b. For each condition, 1500-3000 cells were quantified. In the box-and-whisker plots, the boxes show the 25th to 75th percentiles (with the bar indicating the median and the cross indicating the mean) and the whiskers extend to the 10th and 90th percentiles, with individual data points shown for the lowest and highest 10% of each dataset.

### SynCHOP drives stress-inducible gene expression across multiple retinal cell types

Having developed stronger synthetic CHOP promoters (“synCHOP”), we next used them to evaluate additional retinal cell types that may exhibit stress-inducible expression. In retinal cross-sections from eyes treated with AAV2-pCHOP-GFP, GFP fluorescence was localized predominantly to the ganglion cell layer (Fig. 2i). Because ER stress and related injury responses can also occur in non-RGC retinal populations, we sought to determine whether other cell types might activate pCHOP after injury, and we used the AAV7m8 capsid since it is known to transduce multiple retinal layers after intravitreal injection (Fig. 6a-b). Co-immunostaining for RBPMS (RGCs), AP-2α (amacrine cells), calbindin (horizontal cells), and Sox9 (Müller glia) (Fig. 6b-d) revealed that, following ONC and AAV7m8-pCHOP-GFP-T2A-CaMKII delivery, GFP was expressed not only in RGCs but also in subsets of horizontal cells, amacrine cells, and Müller glia. The GFP expression is particularly strong with the B1 variant (Fig. 6d-e) compared to that with the A2 version (Fig. 6c). These results indicate that ONC-induced synCHOP activation is not restricted to RGCs, and that using broader-transducing capsids with optimized promoters could enable visualization and therapeutic delivery to multiple stress-affected retinal cell types in the injured retina.

**Figure 6.**
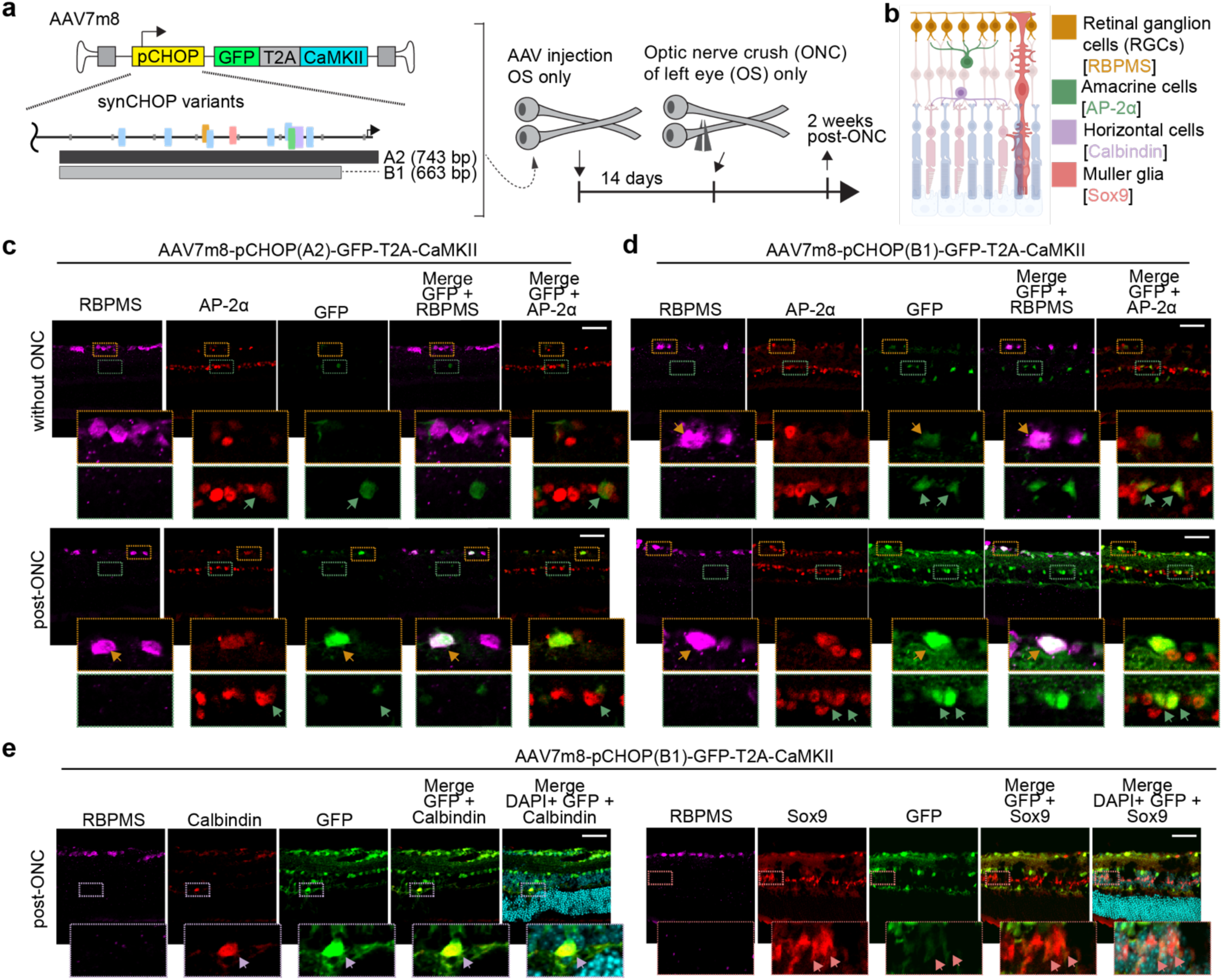
SynCHOP is sensitive to stress of neighboring retinal cells after optic nerve crush. **a**, Schematic of experiment. Mice are injected with AAV7m8 with SynCHOP (A2 or B1) driving expression of GFP-T2A-CaMKII(T286D). Injection and optic nerve crush were performed in the left eye only. **b,** Diagram of retinal cell layers with color-coded diagram of RGC (tan), amacrine (green), horizontal (purple), Muller glia (salmon) cells used throughout the figure. **c-d**, Immunofluorescence images with both RBPMS staining (to label RGCs) and AP-2a staining (to label amacrine cells). **e**, Immunofluorescence images with both RPBMS staining (to label RGCs), calbindin staining (to label horizontal cells), and Sox9 staining (to label Müller glia), in eyes injected with AAV7m8-pCHOP(B1)-GFP-T2A-CaMKII(T286D) post-crush. Scale bar indicates 50 µm.

### SynCHOP drives inducible gene expression after traumatic brain injury

Although optic nerve crush reliably induces retinal ganglion cell (RGC) degeneration, it reflects a surgically imposed injury that diverges from the diffuse, biomechanical forces underlying most human traumatic optic nerve injuries. To model a more physiologically relevant form of traumatic optic neuropathy—such as that sustained following blunt head trauma in war combat, contact sports, falls, assaults, or motor vehicle accidents—we employed a traumatic skull impact setup using an electromagnetically controlled impact device^54–56^. This approach delivers controlled deformative forces to the intracanalicular and/or intracranial segments of the optic nerve, regions that are particularly susceptible to traumatic shock injury. The resulting injury triggers a complex pathological cascade characterized by oxidative stress, inflammatory signaling, blood–brain barrier breakdown, and dysregulated intracellular calcium, culminating in retinal ganglion cell (RGC) degeneration and permanent vision loss^54,55^. We hypothesized that pCHOP and synCHOP could detect injury-induced cellular stress in this context and serve as a stress-responsive molecular readout *in vivo*. Because the sensor reports UPR activity itself which is a core stress pathway shared across insults, rather than the expression of any single retina-specific gene, we expect synCHOP to be relevant in diverse injury types.

To test whether synCHOP can drive inducible gene expression in this traumatic brain injury (TBI) model of traumatic optic neuropathy, we performed intravitreal injection in mice with either AAV7m8-pCHOP(A2)-GFP, AAV7m8-pCHOP(E1)-GFP, or AAV7m8-pCHOP(dead)-GFP, then subjected mice to blunt head trauma (3 consecutive impacts, 48 hours apart), followed by cSLO (Fig. 7a). As expected, we observed some baseline expression prior to head trauma with AAV7m8-pCHOP(E1)-GFP (less so with the A2 variant) but substantially increased GFP was observed 1 week following blunt head trauma (Fig. 7b), and this induced GFP expression was sustained for at least three weeks post-TBI (Fig. 7b). Immunofluorescence was performed on mouse retina 3 weeks post-TBI, which showed GFP fluorescence in RBPMS+ cells (Fig. 7c), mostly strongly with the pCHOP(E1). Overall, this indicates that synCHOP, especially the compact E1 variant, can drive injury-inducible gene expression in this physiologically relevant optic nerve trauma model.

**Figure 7.**
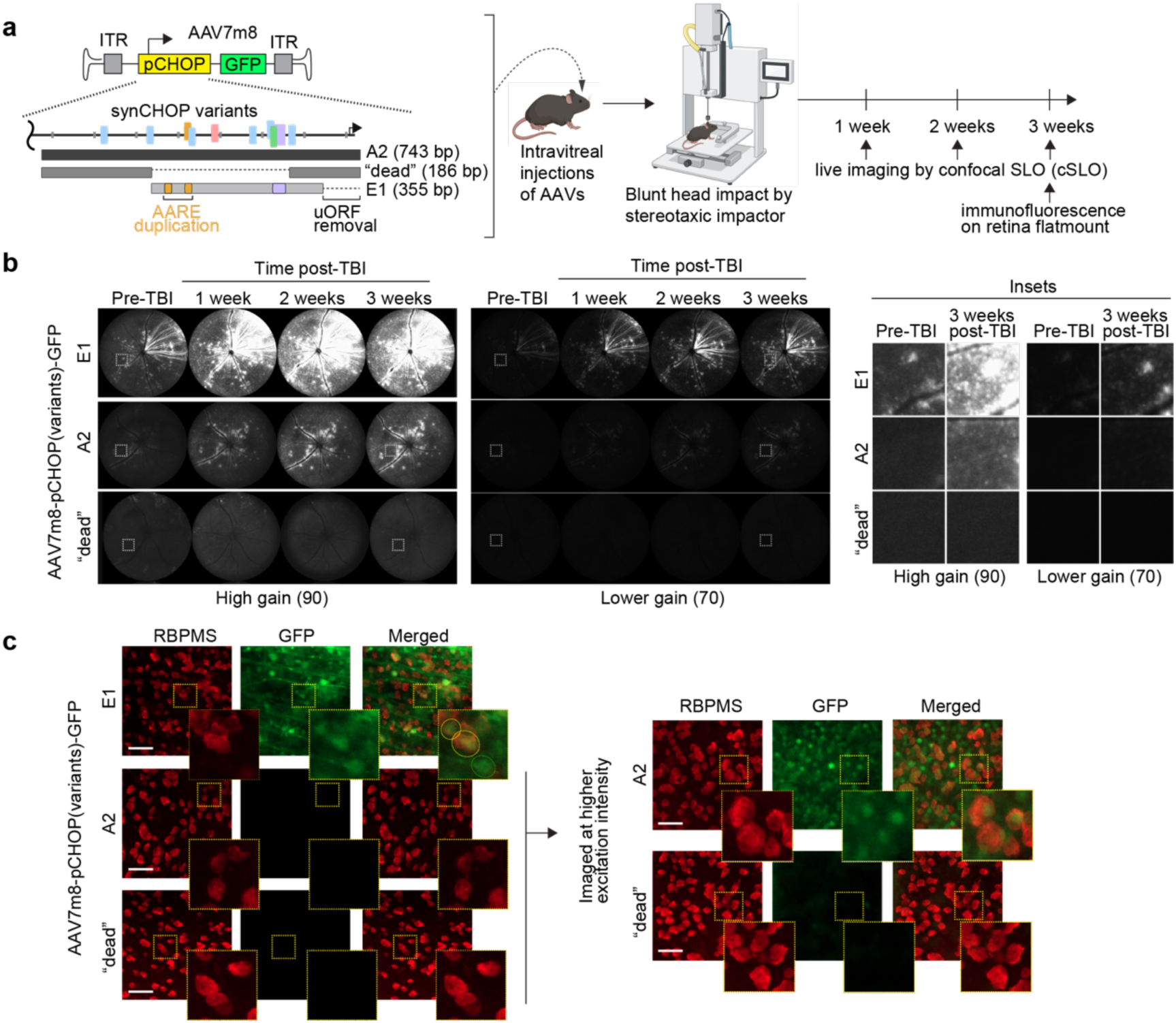
SynCHOP drives stress-inducible gene expression in optic neuropathy induced by traumatic brain injury. a, Schematic of experiment. Mice were injected with designated AAVs and placed on stereotaxic equipment where blunt head injury was administered (3 impacts over 5 days). **b**, Confocal SLO images of pre-TBI, and several timepoints after TBI. All cSLO images are shown with the same gain setting across all promoter variants. The insets show images at higher gain (90) vs. lower gain (70) to facilitate quantitative comparison. **c**, immunofluorescence images of retinal whole mounts. Scale bar indicates 50 µm.

### Long-term neuroprotection of retinal ganglion cells by synCHOP-driven gene expression

We next assessed the ability of synCHOP to drive injury-responsive neuroprotection *in vivo*. We performed intravitreal injection of AAV2-pCHOP-GFP-T2A-CaMKII(T286D) in eyes, 2 weeks prior to optic nerve crush (Fig. 8a). As expected, we noted GFP expression by pCHOP(A2), but much stronger GFP expression driven by B1 and E1 (Fig. 8b-d). RGC survival at two weeks did not differ significantly between A2, B1, and E1 (Fig. 8e). As expected, pCHOP^dead^ did not have GFP fluorescence nor any RGC rescue (Fig. 8e-f). Remarkably, GFP expression remained robust even 3 months after optic nerve crush, particularly in the B1 and E1 groups (Fig. 8b, f). All three pCHOP variants continued to confer robust RGC neuroprotection even at 3 months post-injury (Fig. 8f), underscoring the neuroprotective capacity of CaMKII even in an injury model as severe as ONC^36^. Notably, the synthetic compact pCHOP variant E1 (355 bp) produced a modest but significant increase in RGC survival relative to A2, approaching the level observed in the uninjured contralateral eye (Fig. 8f). These findings highlight the ability of the synCHOP-E1 to sustain long-term injury-induced gene expression despite its compact size.

**Figure 8.**
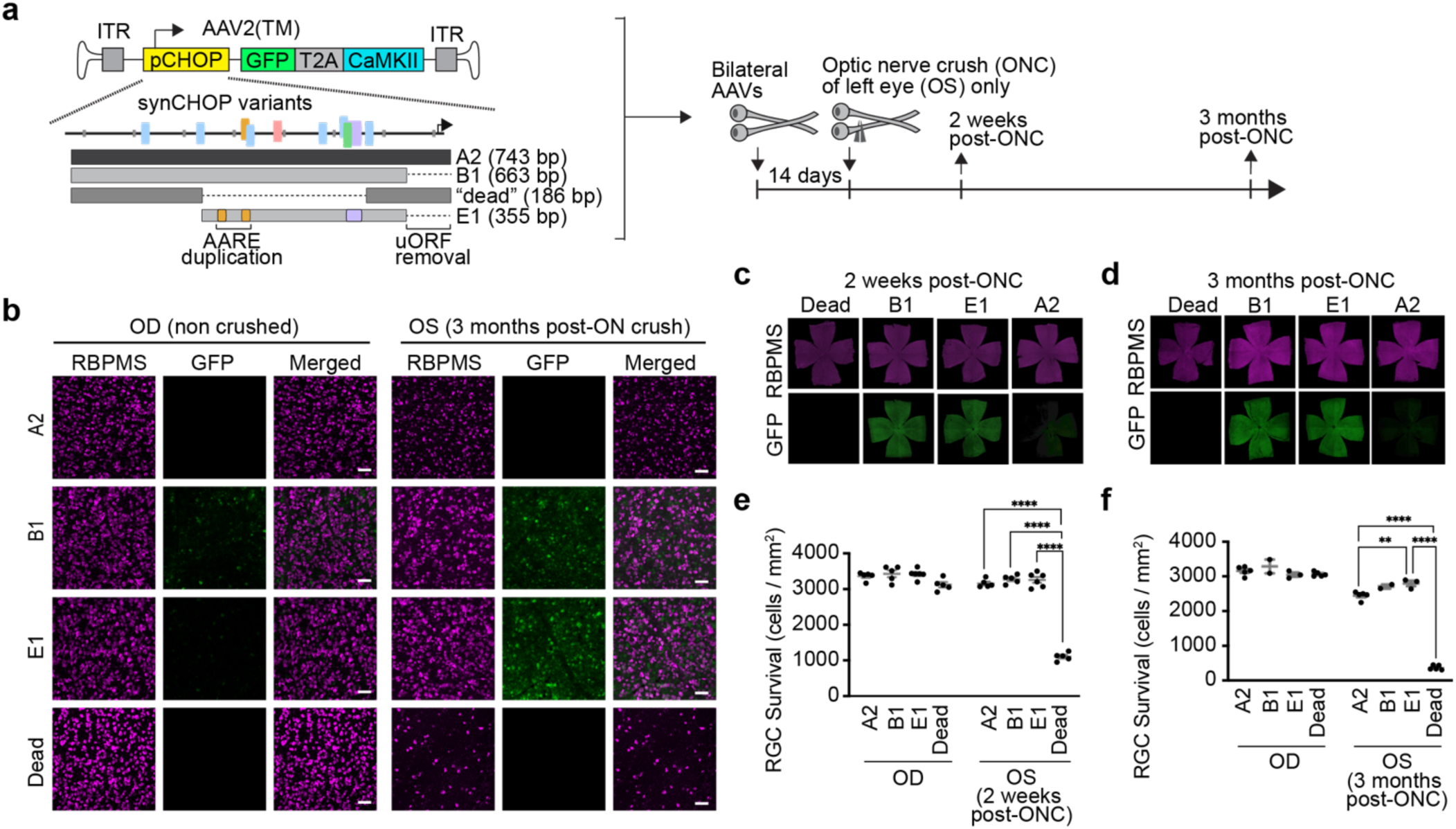
Long-term retinal ganglion cell survival by synCHOP-driven CaMKII(T286D) expression. **a**, Schematic of experiment, in which AAVs were injected 2 weeks prior to optic nerve crush (ONC), then assessed at 2 weeks after ONC and 3 months after ONC. **b**, Immunofluorescence images in non-crushed control eyes vs. in eyes 3 months after optic nerve crush. **c-d**, Immunofluorescence images of retina whole mounts at 2 weeks (c) and 3 months (d) after optic nerve crush. Scale bar indicates 50 µm. **e-f**, Quantitation of RGC count at 2 weeks after ONC (e) and 3 months after ONC (f). Data are presented as mean ± s.d. Each data point represents an independent animal, and the number of data points indicates the biological sample size (n=2-5) for each group. Statistics were performed with unpaired t-test: p<0.0001 (****), p<0.001 (***), p<0.01 (**), p<0.05 (*), and non-significant (ns).

We note that even three months after injury, the GFP fluorescence is still bright, especially with the stronger E1 synCHOP promoter. The PERK-CHOP arm is known to be persistent in chronic ER stress^57,58^, and furthermore, optic nerve injury dysregulates autophagy and proteasomal degradation pathways in RGCs^59^, and degradative capacity is further compromised in chronic injury^60,61^. Such impaired proteostasis may prolong the persistence of long-lived proteins, including exogenous transgene products such as GFP^62^. To address this, we tested AAVs with synCHOP driving expression of GFP with a peptide sequence rich in proline (P), glutamic acid (E), serine (S), and threonine (T) (“PEST” tag) that targets the protein for rapid degradation^63^ (Fig. S10). Confocal SLO shows an initial rise in GFP fluorescence, followed by a decline in fluorescence in most groups over 2-4 weeks after optic nerve crush (Fig. S10). These findings suggest that the temporal profile of synCHOP-driven transgene expression can be further tuned through modulation of transgene product stability.

## Discussion

A central advance of this work is an autonomous mode of therapeutic control in which an endogenous cellular stress signal, rather than an externally administered stimulus, drives therapeutic transgene expression. There is a growing need for gene therapy strategies that couple therapeutic delivery to disease-relevant cellular states. Precisely engineered, disease-sensing control is becoming a valuable therapeutic principle^19,64^. Constitutive expression may be particularly problematic in post-mitotic tissues such as the retina, where AAV-mediated transgene expression can persist for years without dilution. Even therapeutically beneficial molecules may induce cellular stress, off-target signaling, receptor desensitization, or diminished efficacy over time. For example, prolonged exposure to neurotrophic factors such as CNTF or BDNF has been shown to trigger feedback inhibition and impair visual function in some settings^65–67^. These observations highlight the importance of developing regulatory systems that dynamically match therapeutic expression to evolving disease states rather than continuously driving supraphysiologic gene expression.

By leveraging the unfolded protein response as an intrinsic biosensor of cellular dysfunction, we demonstrate that an exogenous CHOP promoter (pCHOP) remains relatively quiescent in healthy retina yet becomes robustly activated following optic nerve injury, consistent with well-established ER stress activation in models of axonal injury^23,68^. Unlike externally controlled inducible systems that rely on small molecules, light, heat, ultrasound, or magnetic stimulation, endogenous stress-responsive promoters autonomously couple therapeutic activation to local disease-associated signaling pathways. Such systems may therefore provide more physiologically matched spatial and temporal control of transgene expression while avoiding the need for repeated external intervention. In our ONC model, pCHOP-driven expression selectively increased in injured retinal ganglion cells and enabled therapeutic delivery of CaMKII(T286D), resulting in significant neuroprotection without exogenous regulators or pharmacologic induction. Importantly, CHOP activity could also be pharmacologically attenuated through PERK inhibition, suggesting that endogenous stress-responsive systems may still retain external tunability when clinically necessary.

Several lines of evidence indicate that the RGC protection we observe is primarily cell autonomous. First, CaMKII signaling is lost specifically in RGCs after injury, and its reactivation within RGCs is sufficient to restore survival^69^. Second, when CaMKII T286D expression is restricted to RGCs using the RGC-specific promoter mSncg, RGC protection was indistinguishable from that achieved with the ubiquitous CAG promoter, demonstrating that cell-autonomous expression of the therapeutic transgene in RGCs is sufficient for protection^69^. Nevertheless, indirect contributions from other transduced or affected retinal cell types cannot be formally excluded. Furthermore, while our present study demonstrates anatomical RGC survival, we must note the caveat that preservation of cell number does not necessarily translate into preservation of visual function. However, because constitutively active CaMKII has previously been shown to protect vision via retinal electrophysiological responses, visual cortex activity and visually guided behavior when expressed constitutively, we predict its stress-gated expression to confer similar benefit.

By positioning disease sensing at a conserved transcriptional convergence point of cellular stress signaling, this design may enable the same regulatory architecture to be adapted to diverse injury contexts. Among components of the UPR, CHOP is the most strongly and reproducibly injury-induced node, integrating signaling from all three UPR branches (PERK, IRE1, ATF6) into a single transcriptional output. CHOP promoter is constitutively poised and accessible, and its injury response is governed by stress-dependent occupancy of activating transcription factors like ATF4. CHOP is not exclusively ER-stress responsive: as a convergence point of the ISR, it is also induced by amino acid starvation, oxidative and mitochondrial stress, and hypoxia. For injury sensing, this convergence is a design feature for the promoter to sense tissue stress from multiple mechanistically distinct insults, but it also implies that synCHOP activity reflects generalized cellular stress rather than any single disease state.

We demonstrate here that endogenous stress-responsive promoters can be rationally engineered to tune therapeutic output. Guided by known ER stress response elements (ERSEs), amino acid response elements (AAREs), and predicted regulatory architecture, we systematically tested promoter truncations, motif amplifications, and combinatorial synthetic variants (“synCHOP”). Several engineered promoters exhibited substantially enhanced stress-inducible expression, indicating that the CHOP scaffold can be modularly optimized for different expression thresholds or activation kinetics. We removed an endogenous inhibitory upstream open reading frame (uORF) within the native CHOP promoter that suppresses downstream transgene expression. Removal of this inhibitory region enhanced transgene protein output, highlighting the contribution of translational regulatory architecture to stress-responsive AAV expression. This finding suggests that promoter performance may be optimized not only through transcription factor binding motifs but also through engineering of endogenous translational control elements embedded within regulatory regions.

Beyond transcription-factor–level tuning, our design exploits a second, translational lever: relief of the inhibitory upstream open reading frame native to the CHOP 5′ leader, a conserved element that restrains CHOP translation through ribosome stalling^51,52^. uORF-mediated repression and its relief are well-established determinants of protein output, and cryptic upstream initiation codons have previously been removed to raise constitutive AAV transgene expression^70^. Here, we deleted this native uORF to increase output from the compact stress-responsive promoter. Notably, this deletion boosted expression while preserving some of the promoter’s injury-gated control.

The development of compact synthetic promoters may also have important translational implications for AAV engineering. The compact E1 promoter retained robust stress responsiveness despite its minimal size, while sustaining long-term neuroprotective transgene expression for at least 3 months following injury. Because AAV packaging capacity remains a major limitation for large therapeutic payloads— including CRISPR-based editors, base editors, multiplexed constructs, and synthetic regulatory circuits— compact promoters may substantially expand the range of deliverable therapeutic systems. In this context, engineered stress-responsive promoters could provide a versatile regulatory framework for next-generation AAV vectors in which therapeutic payload size is constrained. Of note, the persistence of GFP fluorescence months after injury may reflect both sustained activation of the PERK–CHOP pathway and impaired protein turnover in chronically injured RGCs. Notably, the incorporation of a PEST degradation tag and pharmacological inhibition of PERK via dietary administration of GSK2606414 resulted in a trend toward declining retinal GFP fluorescence over time, suggesting the potential for temporal and pharmacological control of synCHOP-driven transgene expression.

Using broader-tropism AAV7m8 capsids further revealed that synCHOP activity following ONC was not restricted to retinal ganglion cells, but extended to Müller glia and horizontal cells. This highlights the potential future utility of using synthetic CHOP promoters to drive injury-responsive gene expression in other cell types. Single-cell RNA-seq atlas of retinal glial and non-neuronal cells have demonstrated dynamic transcriptional responses in Müller glia and microglia after injury^32^. In optic nerve and retina diseases, Müller glia function as key sensors of retinal stress, mounting early reactive responses that include activation of ER stress signaling and unfolded protein response, characterized by induction of ATF4, CHOP, and other stress-responsive genes^71^. Together, these findings suggest that stress-responsive promoters may enable therapeutic targeting not only of directly injured neurons but also of supportive glial and non-neuronal cell populations that contribute to disease progression and tissue remodeling.

Importantly, synCHOP-driven expression was also activated following blunt head trauma in a mouse model of traumatic optic neuropathy, extending these findings beyond the surgically induced ONC paradigm. Because ER stress signaling is broadly implicated across traumatic and neurodegenerative disorders of the central nervous system, engineered CHOP promoters may represent a more generalizable platform for condition-responsive gene therapy beyond the retina. Similar strategies may ultimately be applicable to traumatic brain injury, spinal cord injury, neurodegenerative diseases, and other disorders characterized by proteostatic stress and activation of unfolded protein response pathways. Furthermore, the platform’s design logic is organ-agnostic: the CHOP promoter senses ER stress and unfolded protein response activation, which are convergent stress programs across diverse tissues. The compact promoter can drive any therapeutic payload or inducible crRNA wherever UPR activation is a disease-relevant signal and AAV delivery to target cells is feasible; another example could be cardiac ischemia-reperfusion injury accompanied by ER stress in cardiomyocytes targetable by AAV9 therapy.

Overall, this work establishes engineered CHOP promoters (synCHOP) as modular regulatory elements for “smart” gene therapies that couple therapeutic expression to endogenous cellular stress signaling. More broadly, these findings demonstrate how intrinsic stress-response programs can be repurposed as programmable regulatory modules for adaptive gene therapy. By integrating disease sensing directly into vector design, stress-responsive promoters may enable therapeutic systems that more closely mirror the evolving biology of disease while improving the specificity, safety, and durability of gene delivery. Collectively, several features distinguish this platform: a sensing element positioned at the integrating node of the UPR rather than at a downstream injury gene, an engineering strategy that combines cis-element optimization with relief of an endogenous translational brake to yield compact variants, demonstrated compatibility with CRISPR-based effectors through stress-inducible crRNA expression, and injury-responsive activation across mechanistically distinct insults. Together, these attributes position synCHOP not as a single promoter but as a modular, mechanism-defined toolkit for autonomous, disease-gated gene therapy.

### Limitations of the study

Several limitations warrant further investigation. CHOP activation reflects a broad cellular stress response and therefore may not be entirely specific to a single injury state. In addition, ONC represents an acute and severe injury model that differs from the chronic and heterogeneous progression of human optic neuropathies such as glaucoma. Future studies will therefore be needed to characterize promoter behavior across chronic disease models and diverse retinal injury contexts, as well as to evaluate long-term safety and stability of stress-responsive therapeutic expression.

Furthermore, we note that strong synthetic promoters are also accompanied by higher baseline expression. We believe that tolerance of “leakiness” varies by application, and for retinal gene therapy, the field has historically prioritized reaching suprathreshold expression in target cells^12,72,73^, since gene expression by viral vectors in higher species (such as NHPs, dogs, and humans) tend to be much lower than in mouse models. We believe that absolute transcriptional silence in the naïve state is not a prerequisite for stress-induced therapeutic strategy. In practice, disease-responsive gene therapy would likely to be delivered to tissue that is already diseased or imminently predisposed to disease. Under those conditions, a perfectly tight “off-state” in healthy cells will likely be less important than strong induced expression. We anticipate that disease-responsive gene therapy would be likely deployed in already-affected or susceptible tissue, the operative requirement is high induced output with fidelity to the pathological signal, rather than complete off-state in healthy cells. For pro-survival cargos such as CaMKII isoform used here, modest tonic expression in transduced but unstressed cells is unlikely to be harmful (as constitutive expression or active CaMKII has been reported to preserve vision^69^), whereas the therapeutic benefit is dominated by stronger, stress-gated induction in injured cells.

## METHODS

### Experimental model and study participant details

#### Cell culture

HEK293T cells (American Type Culture Collection) and the reporter cell lines with stable expression of pCHOP-GFP were cultured in DMEM + GlutaMAX (Thermo Fisher) supplemented with 10% fetal bovine serum (FBS; Alstem) and 100 U/ml penicillin–streptomycin (Life Technologies). The cells were maintained at 37 °C and 5% CO_2_ and passaged using standard cell culture techniques. For transient transfection of HEK293T cells, the cells were seeded the day before transfection at 1 × 10^5^ cells/ml. Transient transfections were performed using 3 ml of TransIT-LT1 transfection reagent (Mirus) per mg of plasmid. Unless otherwise specified, each well in a 24-well received 250ng of total DNA. The HEK293T cells were analyzed 1-5 days post transfection, as specified in each experiment.

#### Animals

All animal procedures were performed in accordance with the Association for Research in Vision and Ophthalmology Statement for the Use of Animals in Ophthalmic and Vision Research and approved by the Institutional Animal Care and Use Committee at Stanford University (Administrative Panel on Laboratory Animal Care), as well as the Institutional Animal Care and Use Committee (IACUC) at the University of Pennsylvania. Wildtype male C57BL/6J mice were used for this study and were purchased from Jackson Laboratory (JAX), aged 6-8 weeks at the initiation of experiments, at both Stanford University and the University of Pennsylvania (IACUC #807785). For animals given diet containing GSK2606414 (MedChemExpress), the compound was included into base diet 5053 (PicoLab) in a 50mg/kg concentration (Inotiv-Teklad Diets, Madison WI).

#### Plasmid cloning

Standard molecular cloning techniques were used to assemble constructs in this study.

### Stable cell line production and treatment

Constructs were stably introduced to cells by lentiviral transduction. Briefly, 1.5 million HEK293T cells were plated in one well of 6-well plate in 2 mL culture media. The following day, the transfection mix was prepared by adding 1.76 μg of construct of interest in a pHR vector, 1.26 μg of psPAX2, and 0.55 μg of pMD2g in 0.42 mL of OptiMEM reduced serum media (Thermo Fisher), followed by 10.7 μL of Mirus TransIT-LT1. The mixture was incubated at room temperature for approximately 20 min. Then 45% volume of culture media was removed from the HEK cells and the transfection mixture was added. About 6 hours later, all the media was aspirated and replaced with fresh culture media supplemented with ViralBoost reagent (Alstem). The supernatant was collected 18 hours later and filtered through a 0.45-μm polyvinylidene fluoride filter (Millipore) and Lentivirus Precipitation Solution (Alstem) was added. The virus was precipitated at 4 °C overnight and pelleted by centrifuging at x1500g for 30 min. The pellet was resuspended in 50ul OptiMEM and stored at −80 °C. Cells were seeded 1 × 10^5^ cells/mL in a 24-well plate and 10 μL of virus was added to the cell media immediately after cell plating. Transduced cells were expanded to 6-well plate and selected with 2 μg/mL puromycin. For drug treatments, cells were treated with 5μg/ml of tunicamycin (Millipore Sigma T7765), or varying concentrations as indicated for GSK2606414 (VWR MSPP-T2614).

### Flow cytometry

Cells were dissociated using 0.05% trypsin–EDTA (Life Technologies), resuspended in PBS + 5% FBS + 2mM EDTA and analyzed for fluorescence using a CytoFLEX S flow cytometer (Beckman Coulter). Cells (10,000) from the population of interest (for most experiments, BFP+ gated based on the untransfected control) were collected from each sample and analyzed using FlowJo (v10). Flow cytometric measurements of GFP fluorescence are reported in arbitrary fluorescence units (AFU), which are instrument-dependent and not comparable across different cytometers or acquisition sessions. All samples within a given figure panel were acquired on the same instrument, in the same session, and with identical detector settings; accordingly, all statistical analyses and comparisons were performed within panels. Direct comparison of absolute fluorescence values across panels is therefore not valid, as AFU scales are specific to each instrument and acquisition.

### RNA sequencing

Cells were harvested by trypsinization, pelleted by centrifugation, and washed once with cold PBS. Cell pellets were resuspended in DNA/RNA Shield (Zymo Research, Irvine, CA) and shipped to Plasmidsaurus (San Francisco, CA) for RNA extraction and sequencing. Transcriptome profiling was performed using a high-throughput 3′-end RNA-sequencing protocol. Libraries were generated by reverse transcription using poly(dT)VN primers incorporating sample-specific barcodes and unique molecular identifiers (UMIs), followed by tagmentation and asymmetric paired-end sequencing on an Illumina NovaSeq X Plus platform. Sequencing reads were processed using the Plasmidsaurus bioinformatics pipeline to generate gene-level UMI-deduplicated counts and counts per million (CPM). Raw sequencing data and processed gene expression matrices have been deposited in the NCBI Gene Expression Omnibus (GEO) under accession number GSE354626.

### Analysis of public sequencing datasets

Raw count matrices of single-cell RNA sequencing from control, 12 hours, 1 day, 2 days, 4 days, one week, and two weeks post-ONC mouse RGCs were downloaded from Gene Expression Omnibus (accession number: GSE137398) and merged into a single AnnData object for downstream analysis with scanpy (v1.11.5). Cells with less than 200 genes detected and genes detected in less than 3 cells were filtered out, leaving 105,477 cells for analysis. Cell counts were log-normalized per standard preprocessing procedures. Next, differential gene expression between control RGCs and each time point was conducted using the Wilcoxon rank sum test, with the Benjamini-Hochberg procedure used to control the false discovery rate. Pseudobulk mean expression per timepoint was computed by averaging the raw counts for each differentially expressed gene (DEG) across all cells in that timepoint. Next, significant DEGs across all timepoints were identified as those with a Benjamini-Hochberg-adjusted p-value < 0.05. Induced DEGs were classified as those with a log2 fold change (log2 FC) > 1, and non-induced DEGs were those with a log2 FC < 0.5. “Early” genes were classified as DEGs at 12 hours or 1 day post-ONC, and “late” genes were classified as DEGs at 1 week or 2 weeks post-ONC. DEGs were classified into three temporal profiles: early sustained, early transient, and late onset. The early sustained profile includes genes induced early and induced late (log2 FC > 1 at 12 hours, 1 day, 1 week, and 2 weeks post-ONC). The early transient profile includes genes induced early and not induced late (log2 FC > 1 at 12 hours or 1 day post-ONC, log2 FC < 0.5 at 1 week and 2 weeks). The late onset profile includes genes that are not induced early and induce late (log2 FC < 0.5 and 12 hours and 1 day post-ONC, log2 FC > 1 at 1 week or 2 weeks post-ONC). 319 genes were identified as early sustained, 256 genes as early transient, and 491 as late onset.

To identify genes upregulated and highly specific to injured RGCs as compared to other injured glial cell types in the retina, we extracted genes identified to be upregulated in injured astrocytes, microglia, and muller glia post-ONC^74^. We classified upregulated DEGs that were not included in the glial injury biomarkers as RGC-specific injury biomarkers. To identify genes that were implicated as highly active transcription factors post-ONC, we extracted transcription factors where gene expression in RGCs post-ONC was positively correlated with motif enrichment in upregulated differentially accessible regions post-ONC, as calculated by chromVAR. We downloaded the “GSE184547_atac.TF-RNA.correlations.tsv.gz” file from GEO^75^ and identified transcription factors with Pearson’s correlation coefficients > 0.5 and FDR < 0.05.

### AAV vectors

AAV vectors (AAV2 or AAV7m8) were produced either in house by the Stanford Department of Ophthalmology AAV Core as described^76^ or by AAVnerGene (Rockville, Maryland). Some of the AAVs were of serotype 2 “triple mutant” Y444/500/730F capsid (referred to as “AAV2TM”) that has increased penetrance of retinal cell delivery compared with wild-type AAV2 capsid^77^, and these were produced by AAVnerGene (Rockville, Maryland). All AAV stocks were 10^12^ -10^13^ vg/ml, as determined by quantitative alkaline gel electrophoresis.

### Intravitreal injections

To test the effects of constitutively active CaMKII overexpression, beginning 2–3 weeks before optic nerve injury, we intravitreally injected the wild-type mice with 1-1.5 µl AAV in PBS (6x10^9^ – 1x10^10^ vg/eye) through the sclera 1 mm below the limbus by foot pedal-controlled Picospritzer III–Intracellular Microinjection Dispense Systems (Parker Hannifin). The injection volume and vector genome dose were matched across AAV treatment groups within each experiment to ensure direct comparability.

### Optic nerve crush

Optic nerve crush (ONC) surgeries were performed as previously described^78^, using cross-action forceps (Dumont, RS-5020, Roboz Surgical Instrument) for 3 s or Dumont #5 forceps for 10 s, 2–3 mm behind the globe. Care was taken to avoid damaging the blood supply to the retina.

### Traumatic brain injury

The traumatic brain injury model for inducing traumatic optic neuropathy was performed as described previously^54,55^. Briefly, mice were anesthetized and placed on stereotaxic equipment (Impact One Stereotaxic Impactor; Leica Biosystems, Buffalo Grove, IL, USA). The impact device was equipped with a 5 mm cylindrical flat head hammer and struck at a velocity of 5 mm/s with a strike depth of 1.0 mm. Impacts were delivered with the anterior edge of the impactor hitting the bregma of the skull with a 48-hour interval between impacts, for a total of 3 impacts.

### In vivo imaging

Live mice were imaged according to published techniques^79^. Briefly, *in vivo* retinal images of both eyes were taken using a Spectralis HRA confocal scanning laser ophthalmoscope (cSLO; Heidelberg Engineering, Franklin, MA, USA). Mice were prepared for in vivo imaging by applying a single drop of a mixture of 1% tropicamide and 2.5% phenylephrine to each eye several minutes before anesthesia. The cSLO images were captured using the blue autofluorescence (BAF) channel (486 nm raster scanned laser for excitation and a 500–680 nm bandpass range for emission collection) and the infrared autofluorescence (IRAF) channel (795 nm raster scanned laser for excitation and an 800 nm longpass filter for emission collection). The images were not auto-normalized. To allow for careful quantitative comparison across time points, especially with varying levels of expression levels of different promoters, the same set of multiple gain settings (98, 90, 80, 70, 60, 50, 40, 31) were taken across each mouse at each timepoint, so that a consistent gain level is used to display and compare multiple constructs.

### Retinal flat mount and immunohistochemistry

Two weeks after ONC, mice were perfused with saline and then 4% paraformaldehyde (PFA, Sigma-Aldrich) intracardially. Retinal flat mounts were prepared as described previously^78^. Briefly, the eyes were harvested and postfixed with 4% PFA for 1 h at room temperature. Retinas were dissected and immunostained with one or more of the following antibodies: anti-RBPMS (1:2,000, custom made, ProSci); anti-Sox9 (Abcam), anti-Calbindin (Abcam), or anti-AP-2a (Abcam) overnight for whole-mount staining or for 1 h for retinal (and optic nerve) sections. Samples were then washed in PBS, TBS (50 mM Tris, 150 mM NaCl), or TBS2T (50 mM Tris, 300 mM NaCl, and 0.1% Tween-20) three times for 1 h and then incubated with a fluorescent secondary antibody (1:200 or 1:500 dilution of stock) for 1 h at room temperature. Secondary antibodies included Alexa 647 goat anti-guinea pig IgG (Thermo Fisher Scientific, A21450), Alexa 647 donkey anti-mouse IgG (Thermo Fisher Scientific, A31571), Alexa 594 donkey anti-rabbit IgG (Thermo Fisher Scientific, A21207), Alexa 594 donkey anti-sheep IgG (Thermo Fisher Scientific, A11016), or Alexa 594 donkey anti-mouse IgG (Thermo Fisher Scientific, A21203). Retinal (and optic nerve) sections were counterstained with DAPI to visualize the cell nuclei. Samples were mounted using the ProLong Gold Antifade mounting medium (Thermo Fisher Scientific) or Fluoromount-G (SouthernBiotech). Images were acquired using a confocal laser scanning microscope (Zeiss 880, Olympus, or Nikon E800 microscope). Zones 1, 2, and 3 were designated as a 4096 × 4096 pixel image covering ∼1270 × 1270 µm at 20x magnification on Zeiss confocal LSM 880, and 2-4 fields were taken per zone (as z-stack) for each retina.

### Quantitation of fluorescence intensity

Fluorescence image quantitation was performed using our previously published Matlab script^27^. Microscopy images were acquired using a Zeiss 880 confocal microscope consisting of two channels (red and green) stored in 16-bit .czi format. The red channel (representing RBPMS) was used for RGC cell segmentation, to generate a mask with which to quantitate the green channel and the red channel (see Fig. S4). Images were binarized using adaptive thresholding with sensitivity 0.6, followed by morphological operations to remove noise and exclude elongated, vessel-like artifacts. Specifically, border-connected objects were excluded, and small or narrow features were suppressed using morphological opening with both a disk-shaped structuring element (radius = 3 pixels) and a series of linear structuring elements (15 pixels in length) applied at 0°, 45°, 90°, and 135° orientations. These directional filters selectively eliminated elongated shapes without compromising circular cell profiles. Binary masks were further filtered to exclude objects smaller than 1000 pixels in area. For each segmented object, mean fluorescence intensity was calculated from the raw red and green images, using the same mask. Additionally, image analyses and AI-based segmentation were also performed with NIS-Elements NIS.ai software (version 6.20, Nikon Instruments Inc, Tokyo, Japan), and directly compared to the Matlab script (Fig. S4).

### Quantification of RGC survival

All quantification was performed by investigators masked to condition. Microscopy images were acquired using a Zeiss 880 confocal microscope consisting of two channels (red and green), with zones 1, 2, and 3 were designated as a 4096 × 4096 pixel image covering ∼1270 × 1270 µm at 20x magnification on Zeiss confocal LSM 880, and 2-4 fields were taken per zone (as z-stack) for each retina. RBPMS-positive cells were counted manually by a masked observer, or in an automated fashion using RGCode^80^.

### Experimental design and statistical analysis

Experiments were performed in a masked fashion as described above. Results are presented as means ± standard deviation or as box-and-whisker plots. All statistical tests were performed using GraphPad Prism 10. Statistical significance was determined using Welch’s t test. For experiments comparing two eyes in the same animal, paired t-test was used as indicated. All data are available upon request to the corresponding authors.

## RESOURCE AVAILABILITY

Key plasmids generated in this study will be deposited with Addgene. Additional plasmids and reagents are available from the lead contact upon reasonable request. Data and code availability Bulk RNA sequencing data generated in this study have been deposited in the NCBI Gene Expression Omnibus (GEO) under accession number GSE354626 and will be publicly available upon publication. Any additional information required to reanalyze the data reported in this paper is available from the lead contact upon request.

## AUTHOR CONTRIBUTIONS

LYG, LSQ, YH, JLG conceived the study and designed the foundational experiments. LYG and YS designed the synCHOP constructs. YS generated the stable cell line. LYG, YS, UG, AC carried out the cloning, cell culture, and flow cytometry experiments. LYG, YH, JLG, RW, XX, MSK, KSS, AGR, RMJ, KEU conceived and/or designed the *in vivo* experiments. RW, XX, LYG, HH, LL, CP, CT, HVC, SCA, NO, BC, ARG, AC, RP performed the mouse experiments. HH, LL, BAB, BDA, JLD performed the *in vivo* mouse imaging and interpretation. LYG, RW, XX, CP performed microscopy. LYG, CP, RW, EM, QC, IP performed image quantitation and interpretation. RS, LYG performed bioinformatic analyses. LYG wrote the manuscript. YS, RW, XX, LSQ, JLG revised the manuscript. All authors discussed the results, commented on the manuscript, and approved its final version for submission.

## ACKNOWLEDGMENTS

The authors thank all members of the Lucie Guo lab, Lei Stanley Qi lab, Jeff Goldberg lab, Yang Hu lab, Mara Ross lab, Kenneth Shindler lab, for facilitating experiments and helpful discussions. We thank the Penn Dental Medicine Live Cell Imaging Core (particularly staff member Anuradha Dhingra) for assistance with the Nikon NIS.AI. This work is supported by the NIH Director’s Early Independence Award (DP50D039444) (LYG), Foundation Fighting Blindness Career Development Award (LYG), American Gene and Cell Therapy Career Development Award (LYG), National Institute of Health grant R01EY036028 (JLG, MSK), National Science Foundation CAREER award 2046650 (L.S.Q.), National Institutes of Health grant R01CA266470 and R21AG077193 (LSQ), NIH Director’s Pioneer Award DP1NS137219 (LSQ). The authors also acknowledge support from the Stanford Vision Research Core (P30EY026877), the Penn Vision Research Core (P30EY001583), the F.M. Kirby Foundation, the NIH Shared Instrumentation Grant (S10OD026860), unrestricted fund from the Research to Prevent Blindness, and the University of Pennsylvania Libraries’ Biotech Commons for 3D printing pieces for the in vivo imaging. The graphical abstract was created with BioRender.

## SUPPLEMENTAL INFORMATION INDEX

Figures S1-10 and their legends in a PDF.

