## Supplemental Figures for "Compact synthetic promoters enable autonomous stress-sensing gene therapy circuits"

### Figure S1

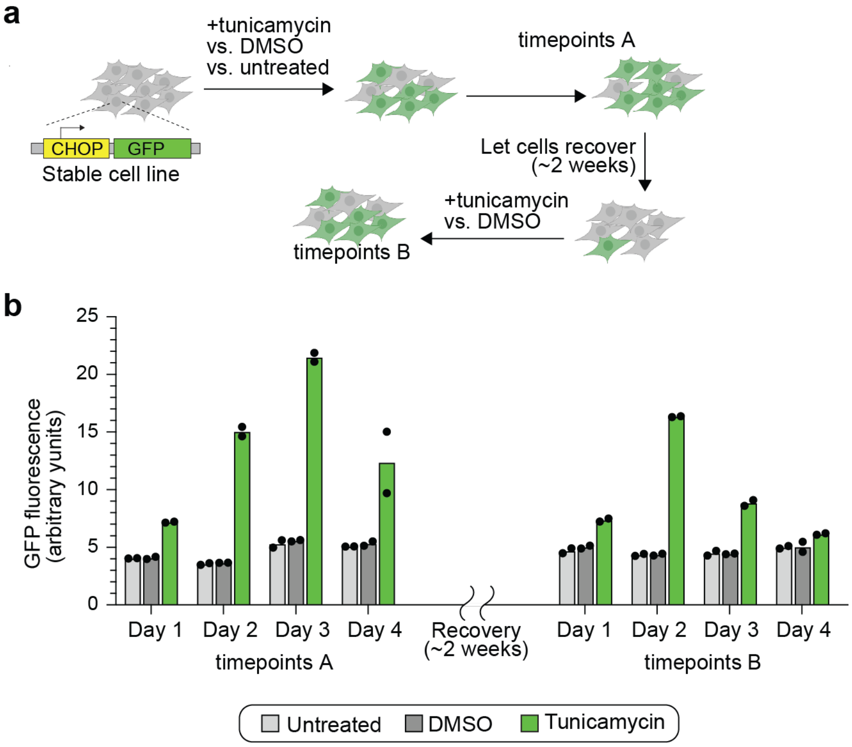


**Figure S1. a,** Schematic of experiment, where HEK293T cells stably expressing pCHOP-GFP were treated with tunicamycin (or mock-treated with DMSO, or untreated), then allowed to recover for 2 weeks, before being subjected to another round of tunicamycin treatment. **b**, Flow cytometry data from experiment described in a. Note that this is a similar experiment to Figure 1d-e, except that the cells were not FAC-sorted. In addition, an untreated control is included at each timepoint.

### Figure S2

**a**

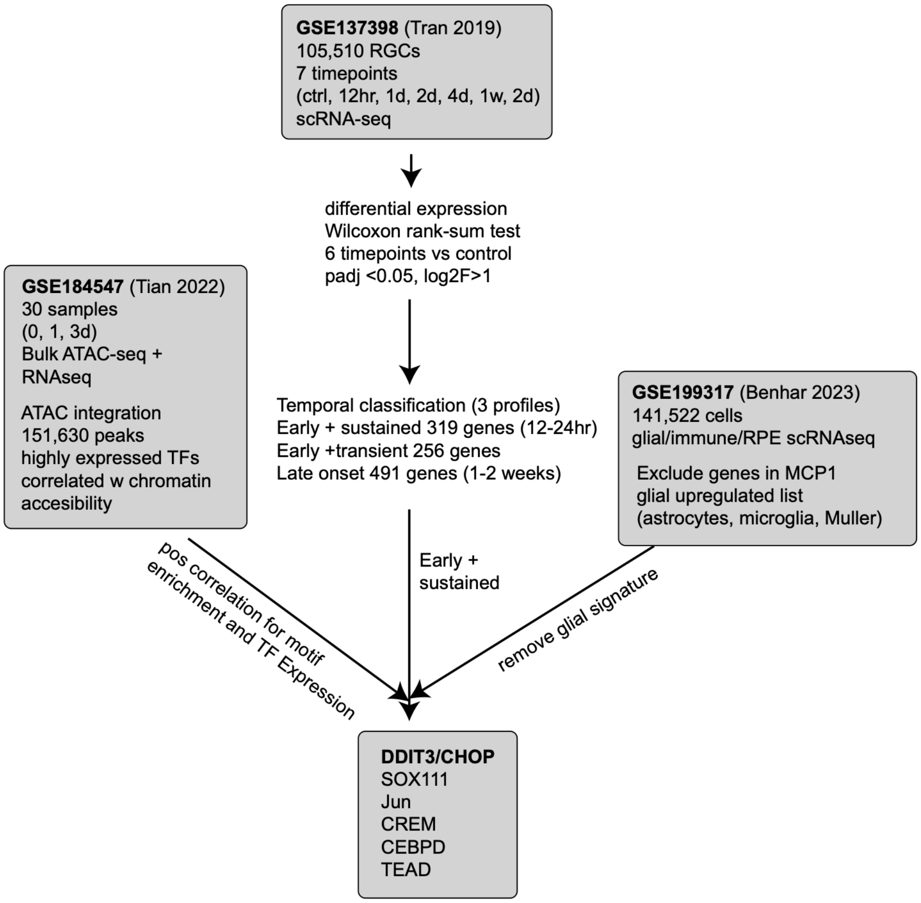



**Figure S2. Integrative multi-dataset prioritization of injury-induced, RGC-specific transcription factors nominates DDIT3/CHOP.** Computational workflow used to nominate transcription factors that are induced early and durably after optic nerve crush (ONC), enriched in retinal ganglion cells (RGCs) rather than glia, and supported by chromatin accessibility. Single-cell RNA-seq of mouse RGCs across seven timepoints was analyzed for differential expression versus control at each post-injury timepoint. Differentially expressed genes were grouped into three temporal profiles—early-sustained, early-transient, and late-onset. The early-sustained set was then filtered against two orthogonal datasets: (i) paired bulk ATAC-seq and RNA-seq of injured RGCs retaining transcription factors whose expression positively correlated with enrichment of their DNA-binding motifs in injury-accessible regions, and glial/immune/RPE scRNA-seq, removing genes belonging to the injury-upregulated signatures of astrocytes, microglia, and Müller glia to enrich for RGC-specific factors. Intersecting these criteria yielded a shortlist of injury-active, RGC-enriched, chromatin-supported transcription factors: DDIT3/CHOP, SOX11, Jun, CREM, CEBPD, and TEAD.

### Figure S3

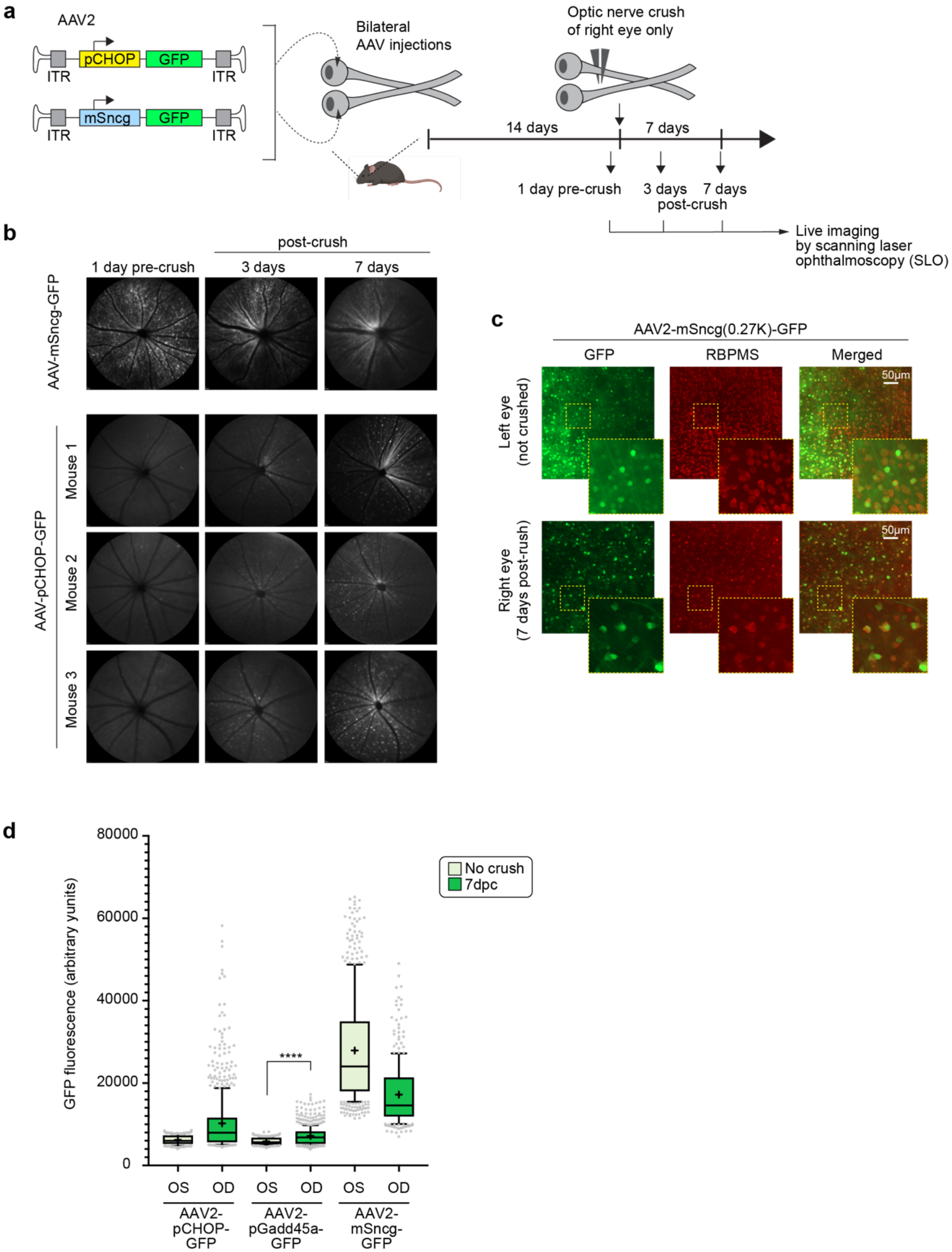


**Figure S3. Comparison of CHOP promoter with cell-specific promoter.** **a**, Diagram of experiment, both the CHOP promoter and mSncg promoter are tested. **b**, Live imaging by SLO of each retina at 1 day before crush, 3 days after crush, and 7 days after crush. **c**, Immunohistochemistry on retinal wet mounts, of RGCs (with RBPMS) and GFP. Scale bar indicates 50 µm. **d**, Fluorescence quantitation of cells from immunofluorescence images. For each condition, 1500-3000 cells were quantified. In the box-and-whisker plots, the boxes show the 25th to 75th percentiles (with the bar indicating the median and the cross indicating the mean) and the whiskers extend to the 10th and 90th percentiles, with individual data points shown for the lowest and highest 10% of each dataset.

### Figure S4

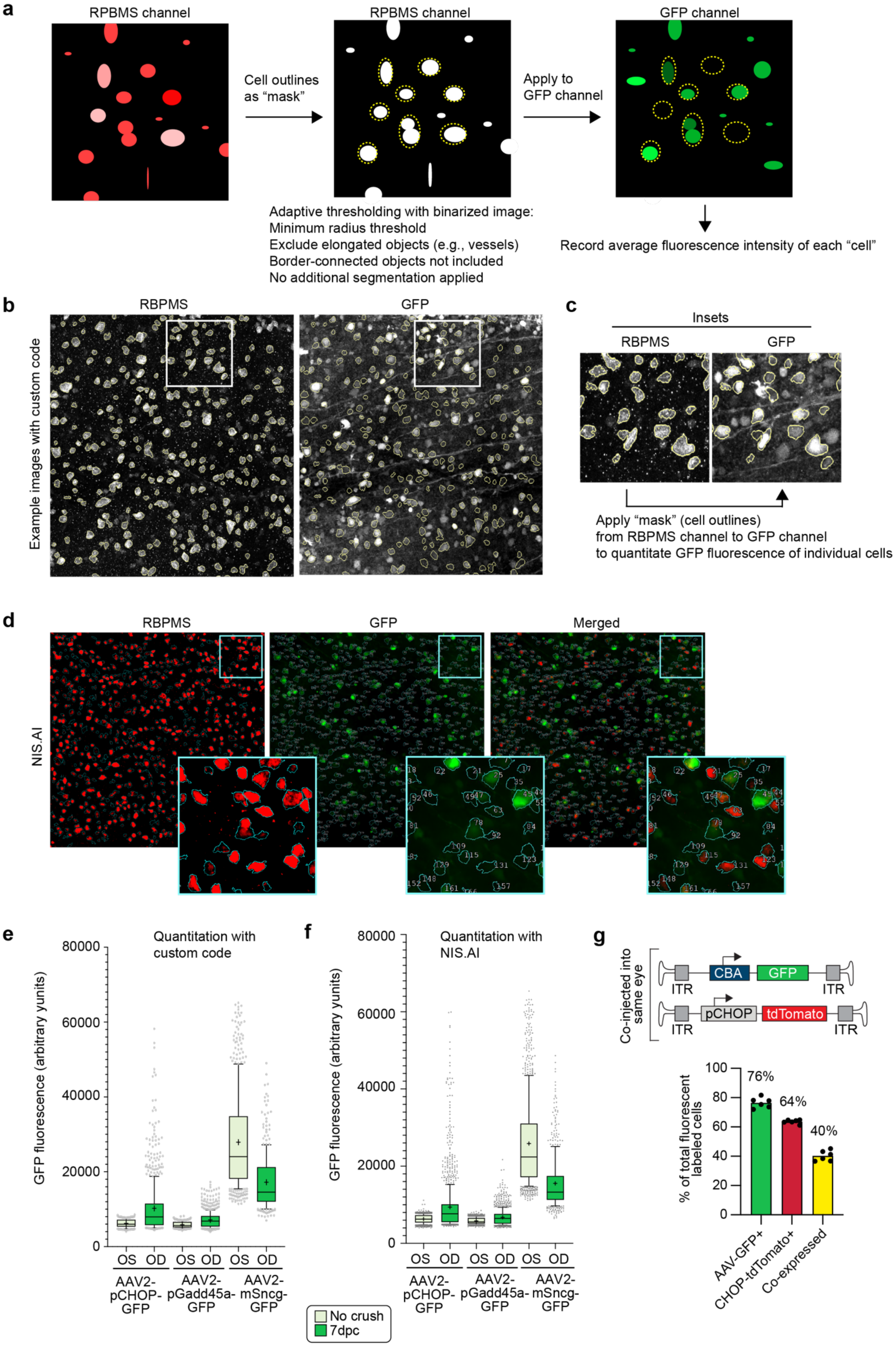


a
RPBMS channel
Cell outlines as “mask”
RPBMS channel
Apply to GFP channel
GFP channel
Adaptive thresholding with binarized image:
Minimum radius threshold
Exclude elongated objects (e.g., vessels)
Border-connected objects not included
No additional segmentation applied
Record average fluorescence intensity of each “cell”
b
Example images with custom code
RBPMS
GFP
c
Insets
RBPMS
GFP
Apply “mask” (cell outlines) from RBPMS channel to GFP channel to quantitate GFP fluorescence of individual cells
d
NIS.AI
RBPMS
GFP
Merged
e
Quantitation with custom code
GFP fluorescence (arbitrary yunits)
80000
60000
40000
20000
0
OS
OD
OS
OD
OS
OD
AAV2-pCHOP-GFP
AAV2-pGadd45a-GFP
AAV2-mSncg-GFP
f
Quantitation with NIS.AI
GFP fluorescence (arbitrary yunits)
80000
60000
40000
20000
0
OS
OD
OS
OD
OS
OD
AAV2-pCHOP-GFP
AAV2-pGadd45a-GFP
AAV2-mSncg-GFP
No crush
7dpc
g
Co-injected into same eye
ITR
CBA
GFP
ITR
ITR
pCHOP
tdTomato
ITR
% of total fluorescent labeled cells
100
80
60
40
20
0
76%
64%
40%
AAV-GFP+
CHOP-tdTomato+
Co-expressed

**Figure S4. Quantitation of single retinal ganglion cells. a,** Schematic of analysis pipeline. Microscopy images consisting of two channels (red and green) were stored in 16-bit .czi format after acquisition using Zeiss 880 confocal microscope. The red channel (RBPMS) was used for retinal ganglion cell segmentation, to generate a mask with which to quantitate the GFP (green) channel. Images were binarized using adaptive thresholding with sensitivity 0.6, followed by morphological operations to apply a minimum radius criterion and exclude elongated, vessel-like artifacts. Border-connected objects (i.e., cells on the edge of the image where only part of the cell is imaged) are excluded. No additional cell segmentation was applied. For each segmented object, the mean fluorescence intensity of both the green (GFP) and red (RBPMS) channels were recorded using the same mask. **b-c**, Example of an image processed by the pipeline described in a. Left panel: RBPMS staining with yellow dotted line designating each object as a mask. Right panel: the mask from the left panel (as yellow dotted lines) applied to the channel of GFP fluorescence of the same image. **d**, Example of an image processed by the Nikon NIS.ai pipeline. **e-f**, Comparison of quantitation by custom code (e) vs. NIS.ai (f). **g**, Quantitation of dual AAV transduction.

### Figure S5

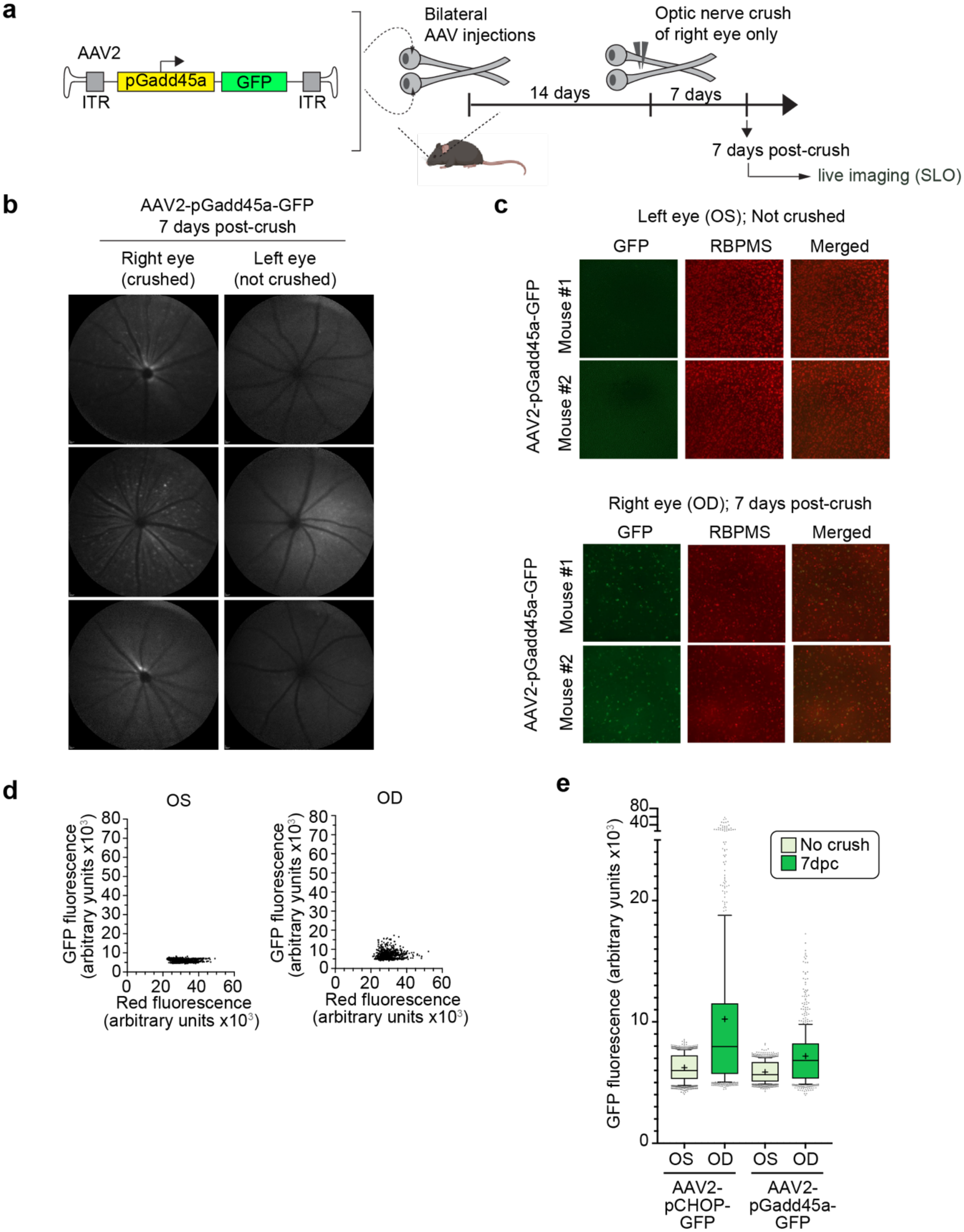


**Figure S5**. **Gadd45a promoter is also responsive to optic nerve crush**. **a**, Diagram of experiment of testing AAV2 with Gadd45a promoter driving GFP expression. **b**, Live imaging by SLO of each retina 7 days after optic nerve crush (only right eye was crushed), **c,** Immunohistochemistry on retinal wet mounts, of RGCs (with RBPMS) and GFP. **d-e**, Single-cell fluorescence intensity quantitation of un-crushed and crushed eyes.

### Figure S6

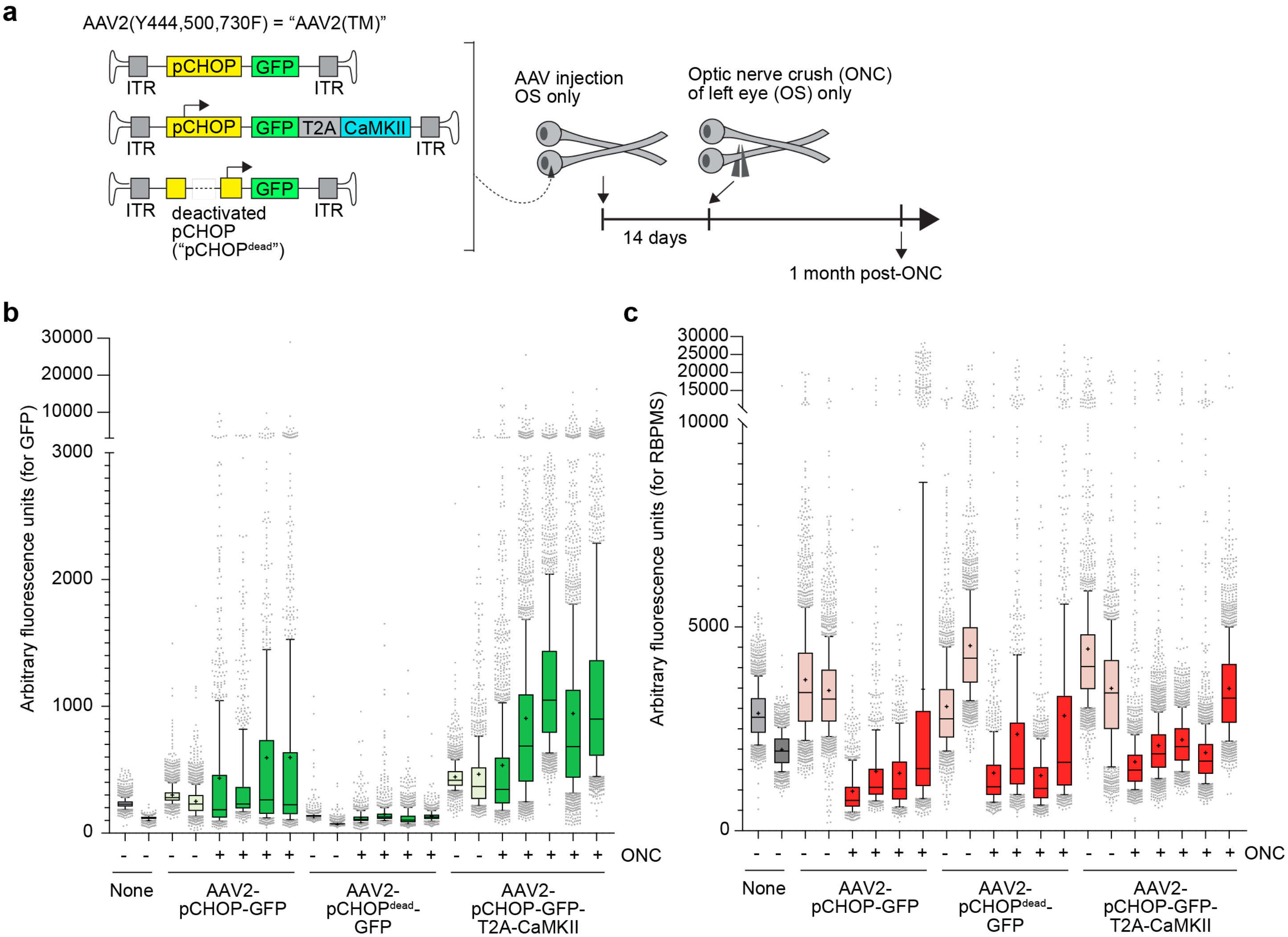


**Figure S6**. **Single-cell fluorescence intensities after optic nerve crush**. **a,** Schematic of experiment. Mice are injected with AAV2(Y444,500,730F)-pCHOP-GFP, or AAV2(Y444,500,730F)-pCHOP-CaMKII, or AAV2(Y444,500,730F)-$pCHOP^{dead}$-GFP in the left eye only, and optic nerve crush was performed in the left eye only. **b-c**, Fluorescence quantitation of cells from immunofluorescence images: GFP (panel b), RBPMS (panel c). For each condition, 750-1500 cells were quantified. In the box-and-whisker plots, the boxes show the 25th to 75th percentiles (with the bar indicating the median and the cross indicating the mean) and the whiskers extend to the 10th and 90th percentiles, with individual data points shown for the lowest and highest 10% of each dataset.

### Figure S7

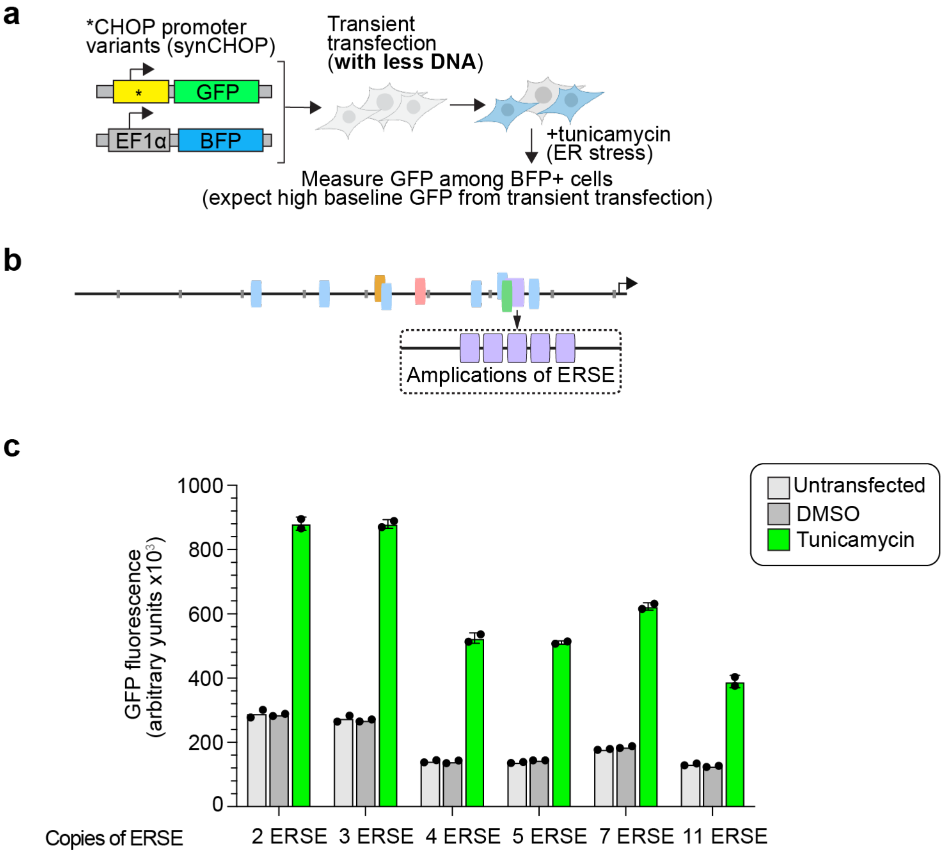


**Figure S7. Synthetic CHOP promoters by ERSE amplification. a,** Schematic of experiment. Transient transfections in HEK293T cells and treatment with the ER-stress inducer tunicamycin. In this experiment, less total DNA was used per transfection (100ng per well in a 24-well plate, compared to 250ng which is used in Fig. 4). **b,** Designs of amplifications of the ER-stress responsive element (ERSE) within the CHOP promoter. **c**, Flow cytometry results of promoter designs from panels b, using less DNA per transfection (100ng per well) compared to Fig. 4i.

### Figure S8

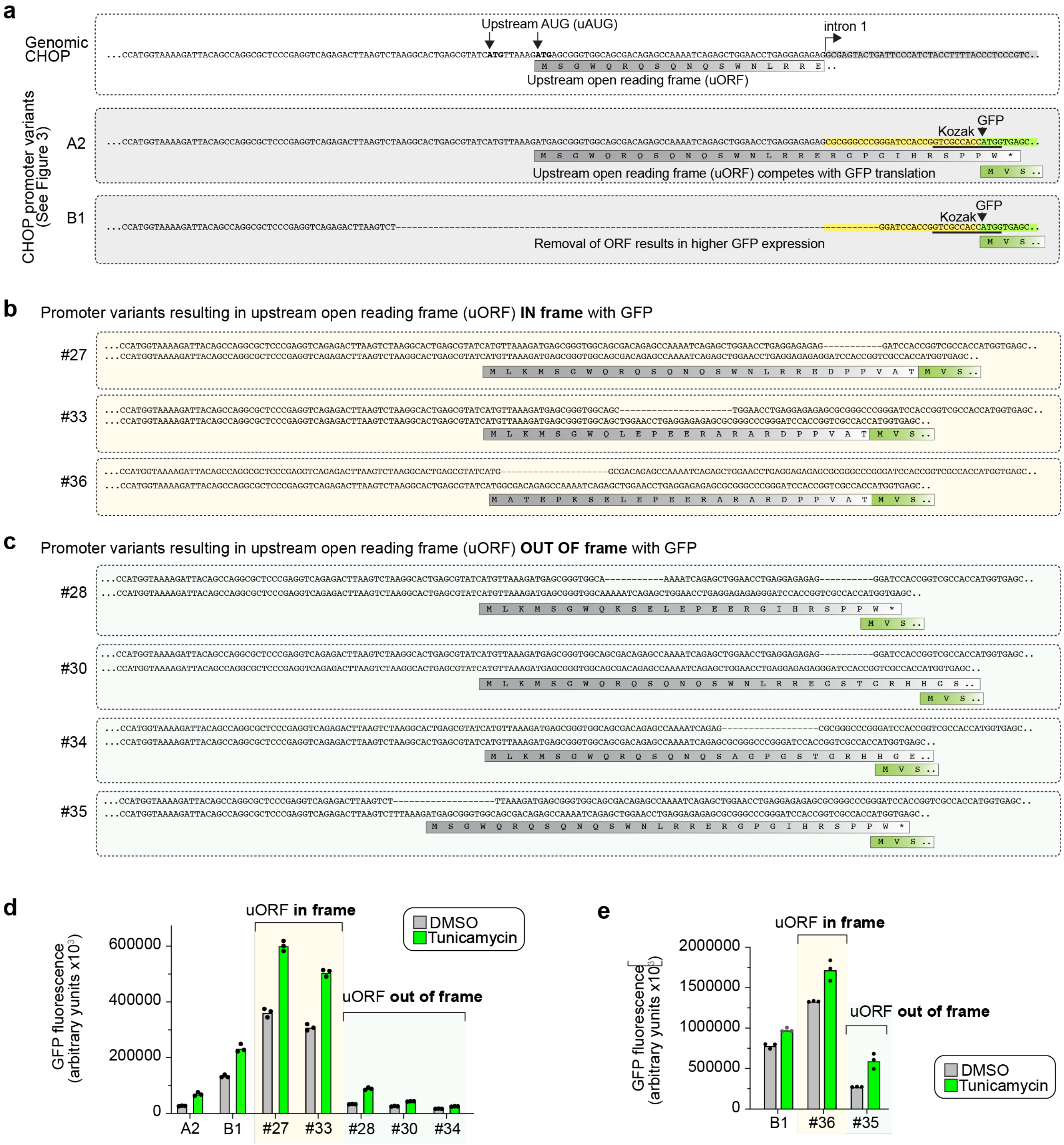


**Figure S8. Enhanced gene expression by removal of upstream open reading frame (uORF). a,** Schematic of genomic CHOP promoter with upstream open reading frame and upstream AUGs, as well as the A2 and B1 variants, in which the A2 variant preserved the uORF but the B1 variant abrogates the uORF. **b**, 3’ truncation variants of the CHOP promoter where the uORF stays in frame with the GFP transgene. **c**, 3’ truncation variants of the CHOP promoter where the uORF is out of frame with the GFP transgene. **d-e**, Flow cytometry data of truncation mutants from panels b and c.

### Figure S9

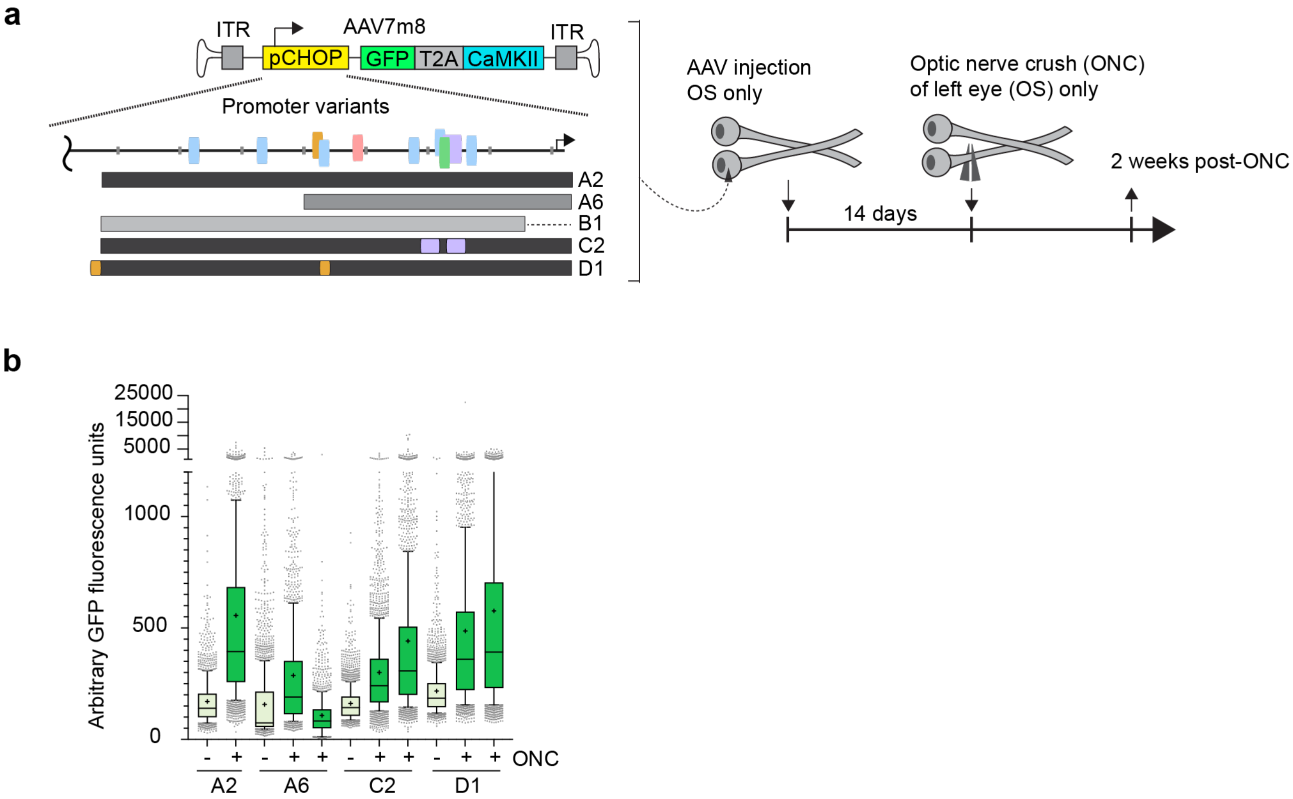



**Figure S9. Stress-responsive gene expression by synCHOP variants**. **a**, Schematic of experiment. AAV7m8 containing engineered CHOP promoters (designed from Fig. 4) driving CaMKII(T286D) were administered by intravitreal injection into left eye only, and optic nerve crush was performed in left eye only, and eyes were examined 2 weeks after optic nerve crush. Please refer to Figure 5 for images. **b,** Fluorescence quantitation of the A2, A6, C2, and D1 constructs. Please note these are the same values as Fig. 5d, but shown here, but with B1 omitted (since was significantly higher than the rest), to facilitate visualization of the differences among these other constructs with lower GFP intensity. For each condition, 1500-3000 cells were quantified. In the box-and-whisker plots, the boxes show the 25th to 75th percentiles (with the bar indicating the median and the cross indicating the mean) and the whiskers extend to the 10th and 90th percentiles, with individual data points shown for the lowest and highest 10% of each dataset.

### Figure S10

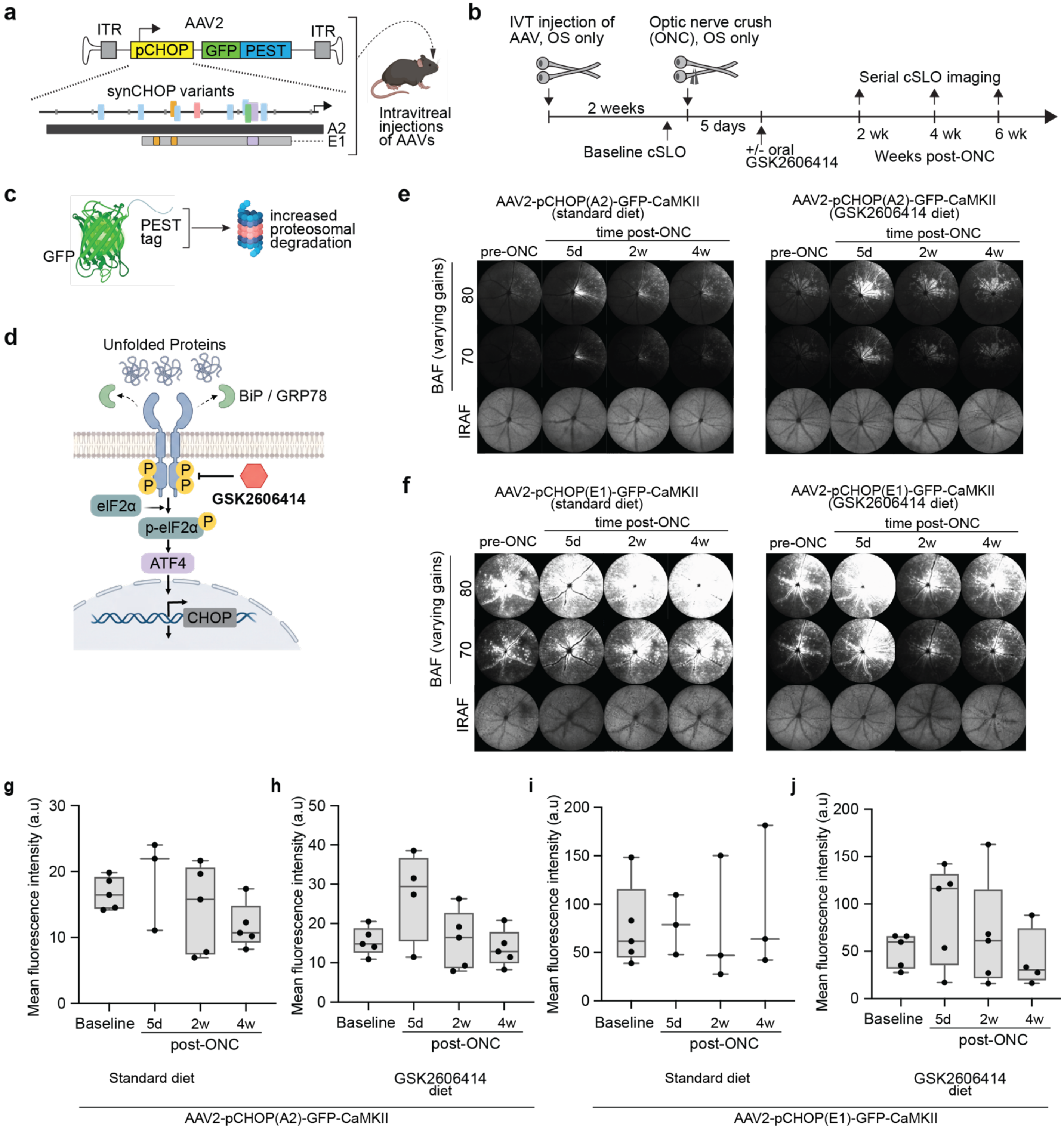



**Figure S10**. **Temporal dynamics of synCHOP-driven expression of destabilized GFP following optic nerve injury. a**, Schematic of experiment with AAVs tested, of A2 and E1 synCHOP driving destabilized GFP. **b**, Experimental timeline, in which some mice were fed standard diet and others were given diet with oral PERK inhibitor. **c-d**, Schematic of PEST tag which targets GFP to proteasome for degradation. **e-f,** Representative confocal SLO images of experiment. **g-j,** Quantitation of cSLO data by mean fluorescence intensity for each image. Each dot represents a single animal. For conditions where n>3, a box-and-whisker plot is shown, where the whiskers indicate the minimum and maximum values, and the box indicates the interquartile range (25-75%), with line inside the box showing the median.
